# Astrocyte-microglia BAFF signaling mediates anxiety in AQP4 autoimmunity

**DOI:** 10.64898/2026.11.29.769913

**Authors:** Fangfang Qi, Vanda A. Lennon, Yong Guo, Caiyun Liu, Jiaying Zheng, Lingxiao Wang, Yue Liang, Shunyi Zhao, Whitney M. Bartley, Aaron J. Johnson, Claudia F. Lucchinetti, Long-Jun Wu

## Abstract

Neuromyelitis optica (NMO) is a severe inflammatory autoimmune neurological disease in which astrocytes are targeted by a pathogenic IgG autoantibody binding to its antigen, the aquaporin-4 (AQP4) water channel. Neuropsychiatric symptoms are a recognized component of the disease, but underlying pathophysiological mechanisms are unknown. The blood–brain barrier has limited the development of animal models recapitulating early events in evolving autoimmune AQP4 astrocytopathy. We have generated a transgenic mouse model incorporating heavy- and light-chain sequences of a pathogenic AQP4-specific mouse IgG that is assembled and secreted when activated by Cre enzyme. Induction of AQP4-IgG_1_ secretion from choroidal epithelium leads to progressive astrocyte-microglia interaction and prefrontal cortical neuronal hyperactivity accompanied by anxiety-like behavior. Single-cell RNA sequencing and cell-cell communication predictions implicate B cell-activating factor (BAFF) signaling from astrocytes to microglia as well as MHC class I involvement in the genesis of prefrontal neuronal hyperactivity. Astrocyte-microglia interaction, neuronal hyperactivity and anxiety phenotypes did not occur in *Aqp4*-null mice and were attenuated by intraventricular infusion of a BAFF-neutralizing IgG or genetic knockout of MHC class I. These findings identify astrocyte-microglia BAFF-MHC class I as a driver of prefrontal neuronal hyperexcitability and neuropsychiatric manifestations in a novel mouse model of NMO. This transgenic model of neurological autoimmunity provides a framework for dissecting pathogenic mechanisms in numerous newly recognized IgG-mediated encephalomyelitides and autoimmune-related affective disturbances.

## Introduction

Neuromyelitis optica (NMO) is a relapsing inflammatory autoimmune demyelinating disease of the central nervous system (CNS) that is severely disabling and estimated to affect half a million people globally ^1,2^. It is initiated by IgG autoantibodies binding to the aquaporin-4 water channel (AQP4) expressed on astrocytes. IgG-AQP4 interaction leads to AQP4 degradation and a multi-faceted astrocytic proinflammatory cascade. Histopathological lesions of fully developed NMO exhibit extensive deposition of terminal complement components, loss of astrocytes, tissue destruction and demyelination ^3,4^. Non-cytodestructive inflammatory lesions exhibit AQP4 loss and morphologically abnormal astrocytes ^5,6^. Remarkably, astrocytopathy can be observed in non-opsonized AQP4-retaining astrocytes remote from destructive lesions ^6^. Neuropsychiatric syndromes including anxiety are an underappreciated manifestation of NMO ^7–9^. Better understanding of the cellular and subcellular mechanisms underlying neuropsychiatric manifestations of NMO, and their pathophysiological and prognostic implications, would improve long term management of this disease.

To investigate cellular and molecular events occurring in the precytolytic phase of antibody-mediated CNS diseases, we generated a transgenic mouse model in which the heavy- and light-chain sequences of an AQP4-specific mouse IgG are positioned downstream of a loxP-flanked STOP cassette, enabling Cre-dependent endogenous AQP4-IgG production. This strategy yielded a minimally invasive mouse model in which choroidal plexus epithelium can be induced to secrete a pathogenic, non-complement-activating AQP4-IgG_1_. We characterized the key pathological features in this model, including sublytic astrocytic dysfunction, microglial activation, focal loss of astrocytic AQP4 and anxiety-like behavior. In the prefrontal cortex (PFC), we identified astrocyte-microglial physical interaction in which signaling via B cell activating factor (BAFF, encoded by tumor necrosis factor superfamily member 13b [*Tnfsf13b*]) promotes neuronal hyperactivity. We further demonstrated major histocompatibility class I (MHCI) involvement in driving glutamatergic hyperactivity. Our study provides new mechanistic insights pertinent to the pathogenesis of neuropsychiatric manifestations in IgG-mediated CNS autoimmunity.

## Results

### Choroid epithelial-secreted AQP4-IgG induces anxiety-like behavior

The AQP4-specific autoantibody that causes NMO is initially produced peripherally. Detection of AQP4-IgG in serum is a contemporary criterion for NMO diagnosis ^10,11^, but it is uncertain how and where the autoantibody penetrates the CNS. To understand pathophysiological processes underlying the diversity of NMO’s currently recognized neurological manifestations ^12^, we established a non-invasive transgenic AQP4-IgG^-flox^ mouse model in which endogenous secretion of AQP4-specific mouse IgG_1_ could be initiated within the CNS, thus bypassing the blood-brain barrier. This involved targeting the choroid plexus epithelium of AQP4-IgG-floxed mice to secrete pathogenic autoantibody either by injecting an AAV2/5-Cre-EGFP virus into the lateral ventricle (Fig. 1a-f) or genetically (*Foxj1*^Cre^:AQP4-IgG^-flox/+^ and *Foxj1*^Cre^:AQP4-IgG^-flox/flox^ mice). The detection of EGFP fluorescence in AQP1-positive choroidal epithelium 28 days after Cre-virus injection (Fig. 1g) confirmed that the Cre-enzyme had selectively localized there. EGFP signal was not seen in macrophages, endothelium or mesenchymal cells of the choroid plexus (Fig. 1 h-j). Furthermore, AQP4-IgG_1_ was detected in cerebrospinal fluid (CSF; flow cytometric binding to live AQP4-transfected indicator cells, Fig. 1k) of Cre-induced mice (heterozygous AQP4-IgG^-flox/+^and homozygous AQP4-IgG^-flox/flox^, Fig. 1l). The negligible AQP4-IgG detected in serum of both mouse genotypes was consistent with autoantibody secretion being restricted to the CSF compartment (Fig. 1m).

**Figure 1.**
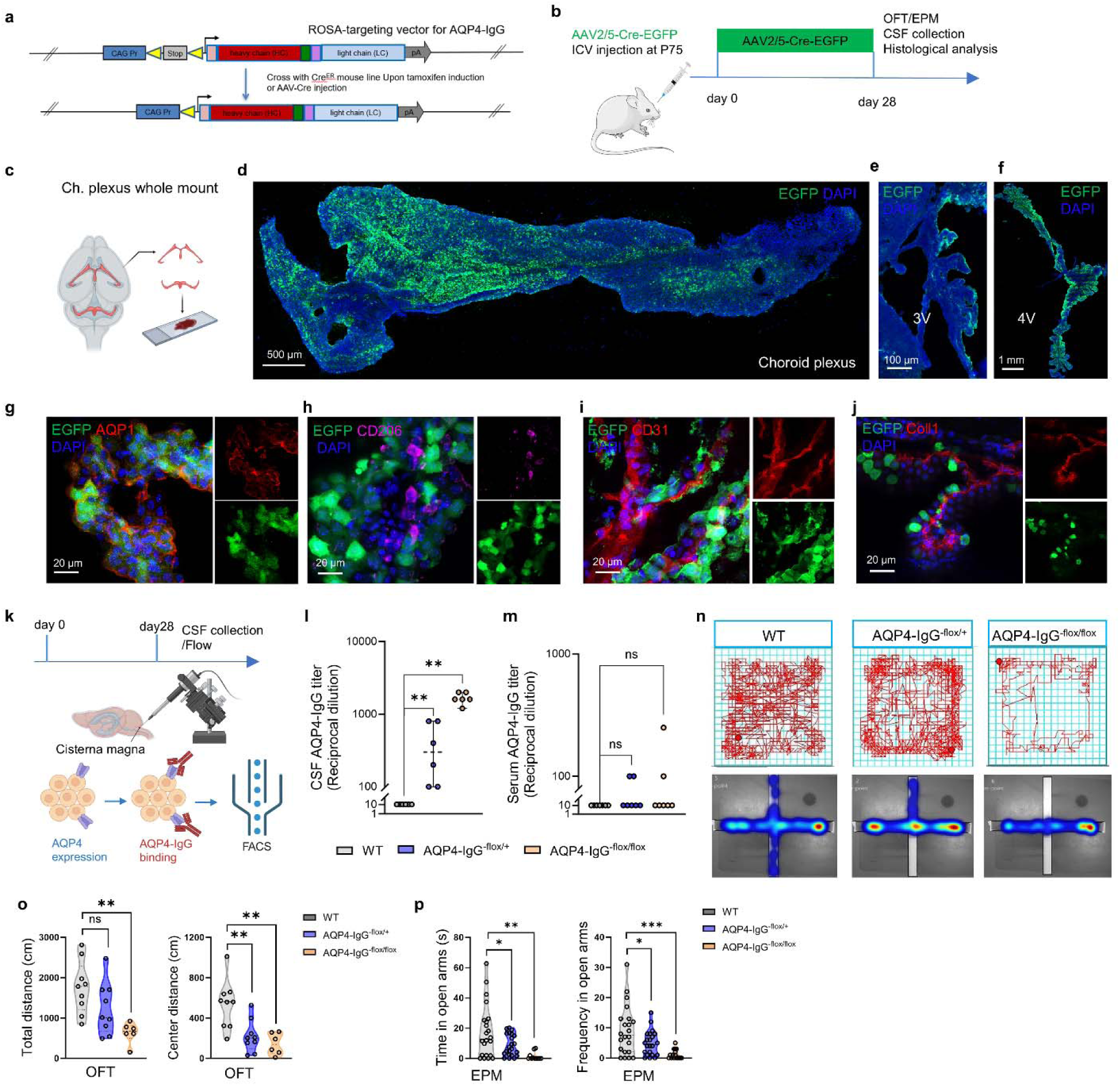
AQP4-IgG secretion by choroid plexus epithelial cells induces anxiety-like behavior **a,** Schematic structure of the ROSA-targeting vector encoding AQP4-IgG_1_. AAV2/5-Cre-EGFP virus was injected into a lateral ventricle of AQP4-IgG^-flox^ mice to induce synthesis and secretion of pathogenic monoclonal autoantibody. **b**, Timeline for AAV2/5-Cre-EGFP injection and behavioral testing (elevated platform maze [EPM] and open field [OFT]), cerebrospinal fluid collection and neuropathological study. c-f, Whole mounts of lateral, 3^rd^ and 4^th^ ventricular choroid plexus reveal AAV2/5-Cre-EGFP-infected epithelial cells as green. g-j, Immunostaining reveals EGFP-expressing choroid epithelial cells (AQP1^+^), macrophages (CD206^+^), blood vessels (CD31^+^) and mesenchymal cells (Coll1^+^). k, Timeline for CSF collection and flow cytometric titration of its AQP4-IgG content (binding to live AQP4-transfected HEK293 indicator cells). l, m, AQP4-IgG titers in CSF and serum of WT mice, AQP4-IgG^-flox^ mice and AQP4-IgG^-flox/flox^ mice. y axis value, reciprocal dilution. The median titers of AQP4-IgG antibodies in CSF of AQP4-IgG^-flox^ mice were 1:300 (range, 1:100 to 1:800; negative range, ≤1:100), of AQP4-IgG^-flox/flox^ mice were 1:1600 (range, 1:1,200 to 1:2,000; negative range, ≤1:100). Mann Whitney test. n, o, p, OFT and EPM trajectory and analysis for wild-type, AQP4-IgG^-flox/+^ and AQP4-IgG^-flox/flox^ mice.

We confirmed that ventricular-secreted AQP4-IgG can reach parenchymal astrocytes, by infusing APC-conjugated AQP4-IgG_1_ (MCAQP4m21 clone mECD) into the lateral ventricle of healthy control mice and detecting it, 14 days later, on astrocytes in overlying prefrontal cortex (PFC) (Extended Data Fig. 1a, b and Supplementary Movie 1). Behavioral testing of heterozygous AAV-Cre-transduced AQP4-IgG^-flox/+^ mice on day 28 revealed that, by comparison to wild-type control mice, those with postmortem evidence of secreted AQP4-IgG_1_ in CSF spent significantly less time in the central arena of the open field test (Fig. 1n, o) and in the open arms of the elevated plus maze test (Fig. 1n, p). None had evidence of motor impairment (Extended Data Fig. 2a, b). *Foxj1*^Cre^:AQP4-IgG^-flox/flox^ mice expressing AQP4-IgG in choroid epithelium, but not *Foxj1*^Cre^:AQP4-IgG^-flox/+^ mice, consistently exhibited anxiety-like behavior, without evidence of altered locomotor activity or motor impairment, as assessed by open-field and Rotarod testing (Extended Data Fig. 2c-g). Despite Cre induced choroidal secretion of AQP4-IgG_1_, anxiety-like behavior did not ensue in mice genetically lacking AQP4 protein (*Aqp4^-/-^*:AQP4-IgG^-flox/+^ mice; Extended Data Fig. 2h). This observation indicated that the behavioral outcome of introducing AQP4-IgG into the CNS compartment required presence of the AQP4 water channel antigen. AQP4-IgG_1_ secretion into the CSF of homozygous AQP4-IgG^-flox/flox^ mice greatly reduced their exploratory activity (Fig. 1o). Because they exhibited sickness-like behavior in both tests of anxiety we restricted subsequent cellular and molecular analyses to heterozygous AQP4-IgG^-flox/+^ mice. The data consistently revealed that selective induction of autoantibody secretion into ventricular CSF resulted in anxiety-like behavior in this transgenic model of neurological autoimmunity.

### Astrocyte-microglia interaction in this model

Astrocytic AQP4 ligation by IgG is required for glial activation and the downstream pathophysiological sequelae that underlie NMO lesion evolution ^13^. We investigated the histopathological changes accompanying anxiety-like behavior 28 days after inducing intrathecal AQP4-IgG production. Multiplex immunostaining of prefrontal cortex (PFC) revealed focal AQP4 loss and reactive microglia and astrocytes (Extended Data Fig. 3a, b; Extended Data Fig. 4a, b) but no detectable demyelination (Extended Data Fig. 4c, d). We visualized astrocyte-microglia physical interaction by combining Z-stack confocal imaging with 3D-rendering (Extended Data Fig. 3 c-e). Sholl analysis revealed reduction in microglial process complexity (Extended Data Fig. 3f, g), a morphological correlate of activated status. It is notable that AQP4 immunoreactivity was preserved in many astrocytes despite binding of pathogenic IgG (Extended Data Figs. 3a, 4a, b).

In an earlier study ^14^, our laboratories demonstrated astrocyte-microglia interaction following spinal subarachnoid infusion of pooled IgG from NMO patients’ sera. Here, to visualize astrocyte-microglia interaction in real time, we generated reporter mice with microglia labeled genetically (AQP4-IgG^-flox/+^:*Cx3cr1*^GFP/+^) and astrocytes labeled by intracerebral viral delivery of tdTomato under the control of *GfabC1D* promoter (AAV9-*GfabC1D*-tdTomato). Colocalization of tdTomato fluorescence with GFAP and S100β immunoreactivities verified viral transfection efficiency and specificity (Extended Data Fig. 5a, b). *In vivo* two-photon imaging allowed longitudinal monitoring of progressive astrocyte-microglia interaction in a single population of neural cells at baseline and on days 3 and 7 during repeated *i.c.v.* injections of AQP4-IgG (Fig. 2a, b and Supplementary Movie 2). Relative to counts from the control-IgG group, the numbers of contacts between astroglia (soma or processes) and microglia (processes) was significantly greater on day 7 of AQP4-IgG injection (Fig. 2c). Together, these findings demonstrate that binding of intrathecally-secreted IgG autoantibody to AQP4 on PFC astrocytes promotes astrocyte-microglia interactions as an early event in this transgenic model of NMO.

**Figure 2.**
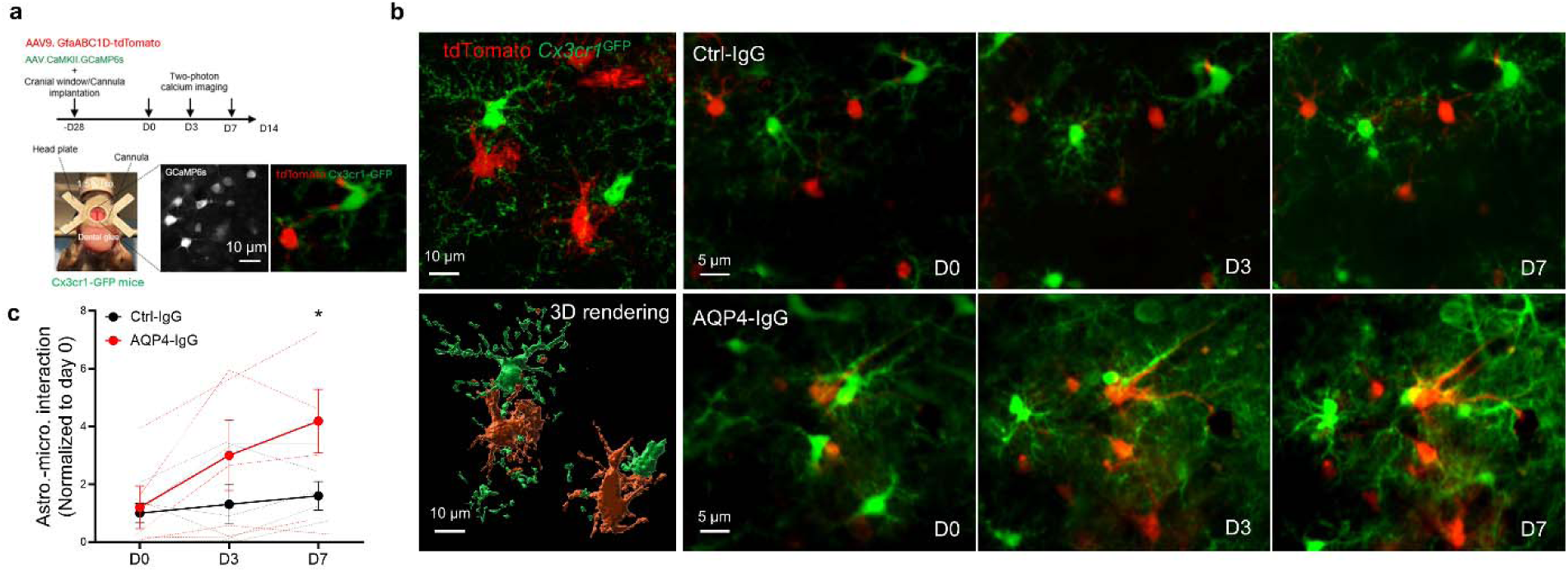
Parenchymal glial activation and interaction in prefrontal cortex stimulated by AQP4-IgG injection into CSF **a**, Experimental timeline. For two-photon imaging, AAVs were injected into unilateral prefrontal cortex (PFC) of *Cx3cr1*^GFP/+^ mice after chronic window surgery (tdTomato to visualize astrocytes; GCaMP6 to monitor neuronal calcium firing). A cannula was implanted in the right lateral ventricle for IgG injection. b, Representative confocal and 3D rendering images of PFC astrocytes (tdTomato) and microglia (*Cx3cr1*^GFP/+^, green) showing astrocyte-microglia interaction and neuronal Ca^2+^ activity (green) in mice receiving Ctrl-IgG or AQP4-IgG_1_ (mECD) by daily ICV injection. c, Astrocyte-microglia interaction area measured *in vivo* in the same PFC field (2-photon imaging; days 0, 3 and 7 of IgG injections).

### AQP4-IgG secreted by choroid epithelium leads to neuronal hyperactivity

Neuronal activity in the prefrontal cortex (PFC) contributes to anxiogenic cellular pathology ^15,16^. Immunofluorescence staining showed an increased number of c-Fos-positive cells in the PFC of AAV-Cre-induced AQP4-IgG^-flox/+^ transgenic mice (Extended Data Fig. 6a, b), of which 98 percent were glutamatergic neurons (Extended Data Fig. 6c-f). This observation is consistent with selective activation of excitatory neurons downstream of IgG binding to astrocytic AQP4. To determine the neuronal mechanisms giving rise to anxiety behavior, we injected an AAV9 vector encoding *CaMKII*-driven GCaMP6s into the medial prefrontal cortex and monitored excitatory activity fiber photometrically in a regional population of neurons (Fig. 3a-d). Signals in the 28 days following induction of AQP4-IgG_1_ secretion documented a progressive increase in calcium firing activity (Fig. 3e, f). Consistent with neuronal hyperactivity, the frequency of calcium transients, defined as Δ*F/F0* > 0.05, also increased (Fig. 3g, h). To further substantiate linkage of neuronal hypersynchrony and anxiety-related behavior, we recorded prefrontal cortical calcium activity in wild-type and AQP4-IgG^-flox/+^ transgenic (control or autoantibody-secreting) mice during elevated-plus maze tests. Enhanced neuronal signaling correlated negatively with time spent in the open arms (Fig. 3i). This indicated a state of hyperanxiety in mice secreting AQP4-IgG_1_ from choroid epithelium (Fig. 3j).

**Figure 3:**
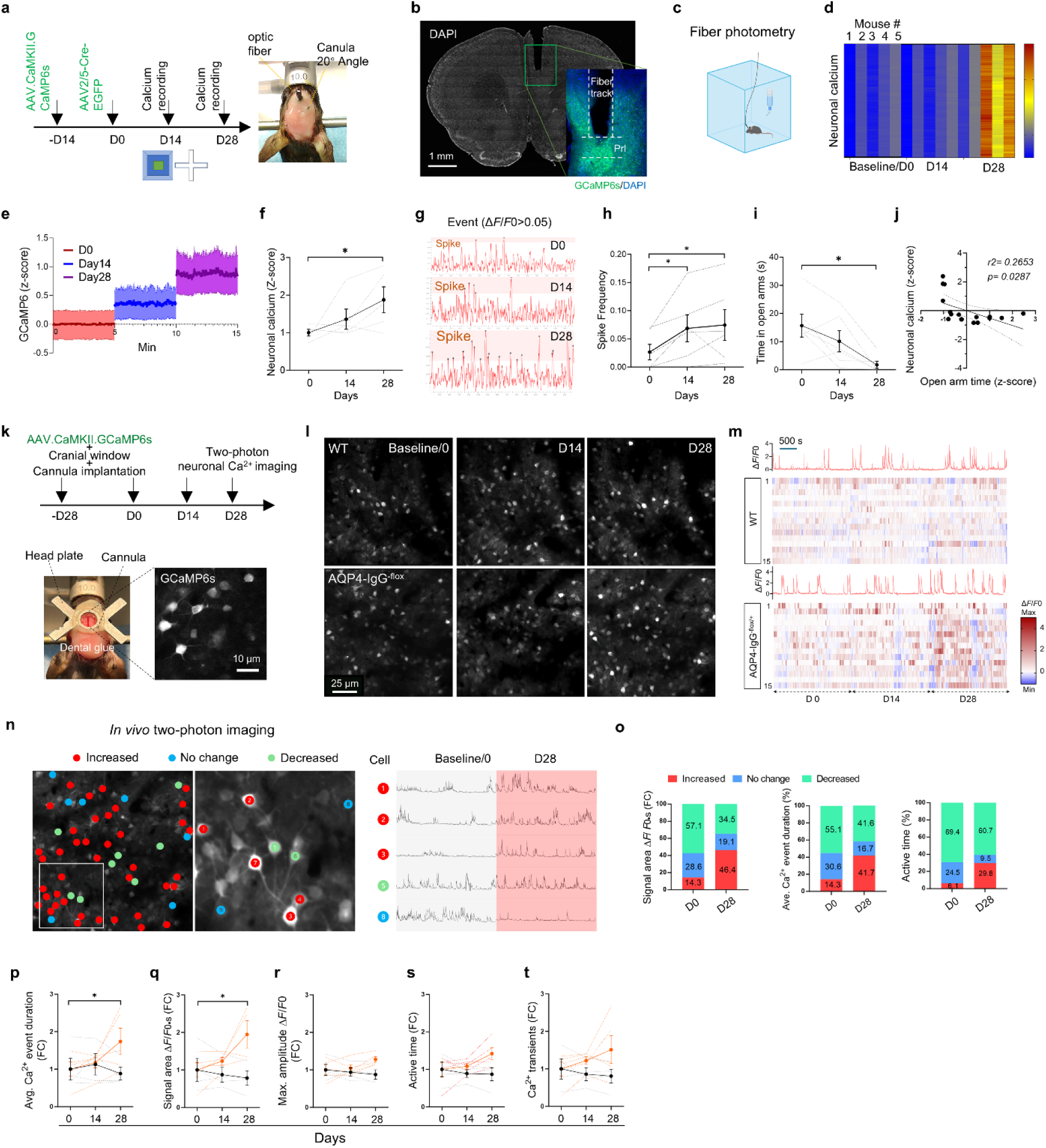
Choroid epithelium-targeted induction of AQP4-IgG secretion causes neuronal hyperactivity in prefrontal cortex (PFC) **a**, Study design: AAV9-*CaMKII*-GCaMP6s virus was injected into the PFC of WT and AQP4-IgG^-flox/+^ mice and an optic fiber and canula were implanted into the ipsilateral ventricle of WT and AQP4-IgG^-flox/+^ mice on day −14. AAV2/5-Cre-EGFP virus was injected into a lateral ventricle on day 0. Behavioral testing and neuronal calcium firing were monitored on days 0, 14 and 28. b, Histologic PFC section shows the implanted optic fiber track above the injection site, the fluorescent signal of neuronal GCaMP6s and DAPI-stained nuclei. c, photometric recording. c, d, Photometric recording via fiber-optic cannula; d, calcium signals recorded in prefrontal neurons of AQP4-IgG^-flox/+^ mice (*n* = 5). WT mice showed no significant differences on days 0 and 28 after AAV2/5-Cre-EGFP virus injection. e, Local PFC neuronal activity was recorded for 5 min on days 0 (baseline), 14 and 28. f, Average Z score of neuronal calcium signals on day 28 was increased compared to that at baseline. g, h, Active spike event frequency (asterisk, Δ*F*/*F0*>0.05) recorded at baseline and days 14 and 28 in a representative mouse; h, quantification (n= 5mice). i, EPM shows the time spent in open arms was significantly less on day 28, relative to the baseline (*n* = 5/group); (j) Correlation between anxiety state (time spent in open arms) and overall neuronal calcium activity). Simple linear regression (one dot= one mouse; n= 5 mice at 3 time points). k, Chronic cranial window allows *in vivo* two-photon imaging of calcium activity in GCaMP6-expressing neurons in the PFC of awake, head-restrained WT and AQP4-IgG^-flox/+^ mice. l, Representative calcium images (average of 1800 frames) of a nominal set of individual neurons studied repeatedly over a 28-day period; m, individual neuronal calcium traces and heatmap (*n* = 15 neurons/group). n, Neuronal calcium activity classification and representative Δ*F*/*F0* traces. Neurons with increased (red), unchanged (blue), or decreased (green) activity, relative to baseline, at day 28 after inducing AQP4-IgG secretion. Higher magnification of boxed area in the middle shows representative cells. Baseline and day 28 fluorescence intensities are shown (gray background and red, respectively) for the same five neurons. o, Percentage of neurons displaying activity changes on day 28 compared to the baseline in Fig. 3n (*n* = 5/group). p-t, Average Ca2^+^ event duration, signal area, maximal amplitude, active time (firing) and Ca^2+^ transients recorded from WT (black line) and AQP4-IgG^-flox/+^ mice (red line). FC: foldchange.

To further characterize the spatial and temporal dynamics of neuronal Ca^2+^ activity, we recorded *in vivo* spontaneous calcium signaling serially from prefrontal cortical neurons by two-photon microscopy (Fig. 3 k-m; wild-type mice, Supplementary Movie 3; AQP4-IgG^-flox/+^ transgenic mice, Supplementary Movie 4). Consistent with the fiber photometric data, calcium firing in neuronal somata increased from a low to high-level (2 to 4-fold) relative to baseline over the 28-day period of AQP4-IgG_1_ secretion. A progressive increase in excitatory neuronal activity was computed from the recordings as a rise in calcium signal area (from 14.3% to 46.4%), in average Ca^2+^ event duration (from 14.3% to 41.7%) and in active time (from 6.1% to 29.8%; Fig. 3n, o). The prolongation of average Ca^2+^ event duration (Fig. 3p) and increase in signal area (Fig. 3q) were further evidence of enhanced neuronal calcium activity. Maximum calcium signal amplitude (Fig. 3r), calcium-active time (Fig. 3s) and Ca^2+^ transient frequency (Fig. 3t) showed no significant trend to increase. These findings demonstrate, in a transgenic mouse model of neurological autoimmunity, that an increasing concentration of astrocyte-targeted IgG permeating the prefrontal cortex parenchyma progressively perturbs neuronal calcium firing.

### Microglia drive the excitatory neuronal hyperactivity underlying anxiety induced by AQP4-IgG

Our experiments have demonstrated, to this point, that cerebroventricularly-delivered AQP4 autoantibody gains access to the perivascular space and PFC parenchyma, binds to astrocytes and initiates their activation and interaction with microglia. Genetic ablation of AQP4 protein abolished these cellular sequelae (Extended Data Fig. 7a, b) and the downstream neuronal hyperactivity (Extended Data Fig. 7c-f and Supplementary Movie 5) and anxiety-like behavior (Extended Data Fig. 2h). To investigate whether activated microglia mediate the neuronal hyperactivity initiated by IgG binding to astrocytic AQP4, we depleted microglia by feeding mice with chow containing PLX3397, an inhibitor of colony-stimulating factor 1 receptor (CSF1R) (Fig. 4a). At week 7, 94% of cortical microglia were ablated. For a subset of mice, control chow was then substituted for PLX3397 chow to allow microglial repopulation (Fig. 4a). Two weeks later, microglial numbers in those mice were 98% of numbers in control mice continuously receiving standard chow (Fig. 4b, c). Microglial ablation markedly attenuated AQP4-IgG-induced anxiety-like behavior in the OFT and EPM, but anxiety-like behavior re-emerged following microglial repopulation (Fig. 4d, e; Extended Data Fig. 7g–i). These data implicate activated microglia as mediators of the anxiety phenotype observed in this transgenic model of neurological autoimmunity.

**Figure 4:**
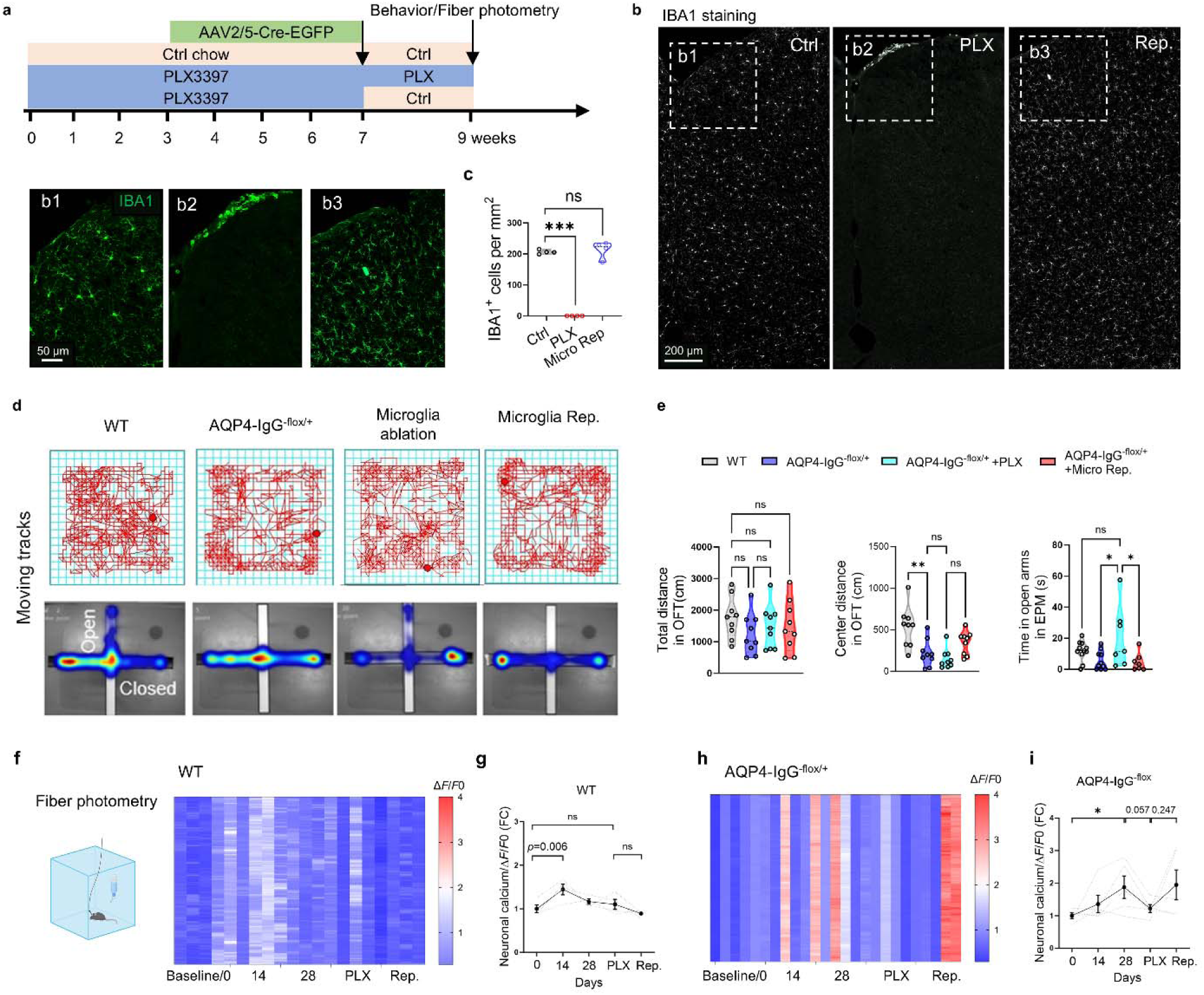
Microglia are required for AQP4-IgG induction of PFC excitatory neuronal hyperactivity and anxiety behavior in AQP4-IgG^-flox^ mice **a**, Timeline for feeding CSF-R1 inhibitor (PLX3397) to ablate microglia, injecting AAV-Cre-EGFP intracerebroventricularly to induce AQP4-IgG secretion into CSF, behavioral testing and monitoring neuronal Ca^2+^ activity. b, c, Representative images and quantification of microglia (IBA1^+^, green in enlarged boxes b1-b3) in control mice (fed Ctrl chow), microglia-ablated mice (fed PLX3397 chow) and mice with repopulated microglia (PLX3397 chow replaced by Ctrl chow after week 7). d, e, Tracked movements in OFT (Upper, *n* = 9 mice/group) and EPM test (Lower, *n* = 7-11 mice/group) (d); total distance and distance spent in center area of OFT (e) and in open arms of EPM for WT mice, AQP4-IgG^-flox/+^ mice, AQP4-IgG^-flox/+^ mice with microglia ablated, AQP4-IgG^-flox/+^ mice with microglia repopulated (Rep). f-i, Fiber photometry recording, heatmap and neuronal calcium activity (Δ*F*/*F0*); fold changes (FC) after AAV-Cre-EGFP virus i.c.v. injection (same groups as d).

To determine whether microglia sustain neuronal hyperactivity, we assessed prefrontal cortical neuronal calcium signaling before and after microglial ablation and repopulation. Microglial ablation markedly suppressed neuronal calcium activity in AQP4-IgG_1_-secreting mice but, following microglial repopulation, neuronal activity increased to levels comparable to those observed on day 28 (Fig. 4f–i). These findings establish microglia as critical drivers of excitatory neuronal hyperactivity underlying the anxiogenic phenotype in this transgenic mouse model of neurological autoimmunity.

### Transcriptomic changes in prefrontal cortex-residing cells exposed to AQP4-IgG_1_ secreted from choroidal epithelium

To investigate transcriptomic responses to IgG-initiated astrocytopathy in this transgenic mouse model of neurological autoimmunity, we performed single-cell RNA sequencing (scRNA-seq) of PFC resident cells harvested from wild-type mice (Fig. 5a; 9,199 cells from two pooled samples; total of six mice) and from mice secreting AQP4-IgG into CSF for 28 days (5, 995 cells from two pooled samples; total of six mice). Annotation by established cell-type specific marker genes (Extended Data Fig. 8a, b) enabled characterization of 13 distinct cell clusters. Microglia, macrophage, oligodendrocyte precursor (OPCs), T cell and astrocyte populations had highest numbers of differentially expressed genes (DEGs; Extended Data Fig. 8c).

**Figure. 5.**
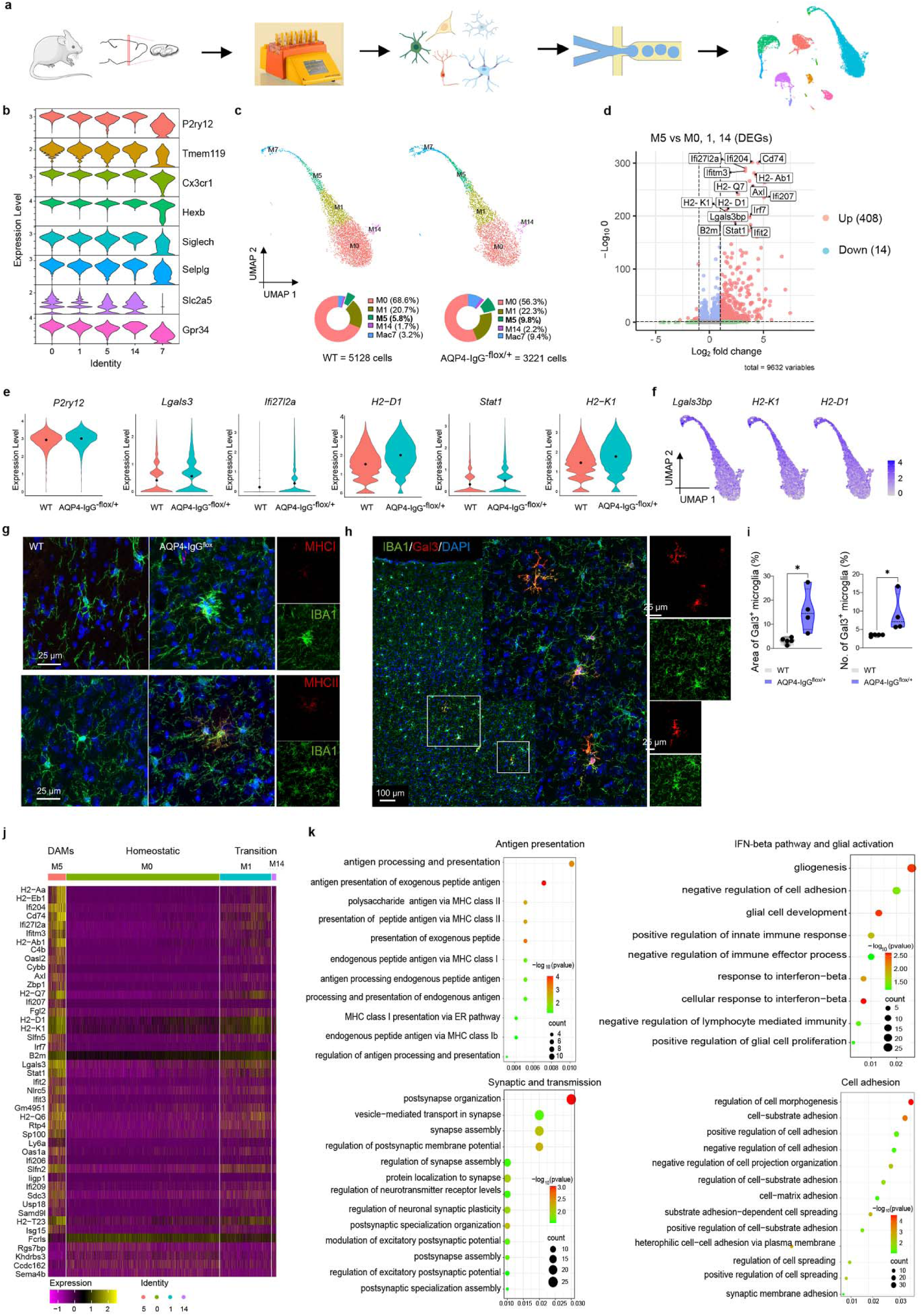
Transcriptomic and functional profiles of disease-associated microglia. **a**, Workflow for scRNA-seq analysis of PBS-perfused, enzyme-dissociated PFC-residing cells (14,814 total cells) from WT mice and AQP4-IgG^-flox/+^ mice induced to secrete AQP4-IgG into CSF by i.c.v. injection of AAV-Cre-EGFP virus (three individual PFCs pooled per group). b, Violin plots show expression of selected marker genes in microglial/macrophage subclusters: homeostatic microglia (clusters 0, 1, 5 and 14) and macrophages (cluster 7). c, UMAP representation of microglial subclusters identified in AAV-Cre-EGFP virus-injected WT and AAV-Cre-EGFP virus-injected AQP4-IgG^-flox/+^ mice. Microglial subclusters M0, M1, M5, and M14 were identified; M5 corresponds to disease-associated microglia (DAMs), and Mac7 represents macrophages. Lower panel: pie charts show the proportion of each microglial/macrophage subcluster in WT (5,128 cells from 2 pooled PFCs) and AQP4-IgG^-flox/+^ mice (3,221 cells from 2 pooled PFCs). d, Volcano plot of differentially expressed genes (DEGs) in cluster M5 (DAMs) compared to combined baseline clusters (M0, M1 and M14). Genes with adjusted *P* ≤ 0.05 and log fold change ≥ 1 are highlighted in red (upregulated), blue (downregulated) or green (no change). e, Violin plots show mean expression and variance of representative DEGs, comparing WT versus AAV-Cre-EGFP-induced AQP4-IgG^-flox/+^ mice. f, UMAP feature plots for *Lgals3bp*, *H2-K1*, and *H2-D1* expression across microglial subclusters. g-i, Immunostained prefrontal cerebrocortical sections from WT mice and AQP4-IgG^-flox/+^ mice validate selected microglial markers identified by scRNA-seq: MHC-I (*H-2Kd*/*H-2Dd*), MHC-II (g), Galectin 3 immunoreactivities (h, encoded by *Lgals3bp*); quantification of area and number of Gal3^+^ microglia (i). j, Heatmap of the top 50 upregulated and 10 downregulated DEGs in the M5 microglial subcluster compared with M0, M1, and M14. k, Gene Ontology enrichment analysis of DEGs in j, comparing M5 versus M0, M1, and M14. Dot size indicates the number of DEGs associated with each Gene Ontology term; color indicates adjusted *P*-values.

We analyzed 4 subclusters identified by astrocytic lineage gene markers, *Aqp4* and *Aldh1l1,* to investigate the transcriptomic signature of astrocytes activated by intrathecal AQP4-IgG_1_ secretion (Extended Data Fig. 8b, d). DEGs revealed robust enrichment of cell adhesion, TNF signaling, and immune response pathways (Extended Data Fig. 8e, f). Differences in dynamic ratios of unspliced pre-mRNA to spliced mRNA in cells of clusters 2 and 3 (determined by RNA velocity analysis) suggested they were activated and transitioning from original clusters 0 and 1 (Extended Data Fig. 8g). Analysis of myeloid populations identified subclusters 0, 1, 5 and 14 as microglia based on expression of the homeostatic markers *P2ry12*, *Tmem119*, *Cx3cr1* and *Hexb*; subcluster 7 was annotated macrophage based on expression of *MRC1* and *LYZ*. Microglial DEGs were enriched in chemokine signaling, antigen processing and presentation, and glutamatergic synapse pathways (Fig. 5b, c and Extended Data Fig. 8e, f). RNA velocity analysis indicated that cluster 1 microglia represented an intermediate state transitioning from homeostatic (M0) toward disease-associated (M5) (Extended Data Fig. 8h). Expression of *Lgals3* and *Axl* genes was low in M0, M1 and M14 subclusters, but high in the M5 subcluster. M5 also highly expressed interferon-responsive genes (*Ifi207*, *Ifitm3*, *Ifi27l2a*, *Ifit2* and *Stat1*) and antigen-presentation genes (*H2-Q7*, *CD74*, *H2-D1*, *H2K1*) (Fig. 5d, e). Importantly, expression levels of M5 signature genes, including *Lgals3, Ifi27l21, H2-D1, H2-K1* and *Stat1*, were higher in microglia derived from AQP4-IgG-exposed PFCs (Fig. 5d, f). These results indicate that the AQP4-IgG-driven astrocytic autoimmune response exerts non-cell autonomous effects on microglia. To validate the predictions of the sc-RNA-seq findings, we investigated microglial expression of MHCI protein (encoded by *H2-D1* and *H2-K1*) and galectin-3 (encoded by *Lgals3*) in PFCs of wild-type and AQP4-IgG-secreting mice. Microglia expressing both Galectin-3 and MHCI immunoreactivities were readily detected in PFCs of AQP4-IgG-secreting mice, but few were detected in wild-type mice (Fig. 5g-i).

Transcriptional changes were prominent in AQP4-IgG-exposed disease-associated microglial cluster M5 in PFC tissue lacking histopathological evidence of astrocytolysis. We therefore analyzed the top 50 upregulated and 50 downregulated DEGs in M5 microglia relative to homeostatic M0 and transitional M1 and M14 clusters (Fig. 5j). Gene ontology analysis revealed M5 subcluster enrichment in biological processes related to antigen presentation, interferon signaling, glial activation, synaptic transmission and cell adhesion/communication, indicating substantial reprogramming (Fig. 5k). The findings imply that AQP4 autoantibody-initiated astrocytic perturbation drives microglial transition toward a disease-associated state in this transgenic mouse model of NMO.

### AQP4-IgG promotes astrocyte-microglia interaction via BAFF signaling

Cell–cell communication analyses, focusing on signaling pathways with potential to influence neuronal activity, yielded insight into the interaction between disease-associated M5 microglia and AQP4-IgG-activated astrocytes. For this analysis, we evaluated all ligand/sender-receptor/receiver pairs expressed in astrocytes and microglia and focused on astrocyte-derived ligands with the most strongly predicted regulatory influence on genes that were transcriptionally increased or decreased in the M5 microglial subcluster. NicheNet^17^ analysis identified putative ligand–receptor interactions associated with inflammatory responses and cell adhesion in astrocyte–microglia crosstalk, including *Tnfsf13b*/*Tnfrsf13b*, *Tnfsf13b*/*Tnfrsf17*, *Tnf*/*Tnfrsf1b*, *Tnf*/*Tnfrsf1a*, *Vcam1*/*Itga9*, *Icam1*/*Itgax*, *Itgam*/*Icam1* (Extended Data Fig. 8i). Complementary sender–receiver gene analysis identified an association between astrocytic expression of *Tnfsf13b*, encoding BAFF, and increased expression of the MHCI genes *H2-K1* and *H2-D1* in microglia (Fig. 6a, b). *Tnfsf13b* gene transcripts in astrocytes were significantly decreased in *Aqp4*-knockout mice secreting AQP4-IgG (Fig. 6b). Consistent with the transcriptomic predictions, RNAscope *in situ* hybridization performed on PFC tissue sections derived from mice secreting AQP4-IgG revealed a significant upregulation of *Tnfsf13b* expression (Fig. 6c, d).

**Figure. 6.**
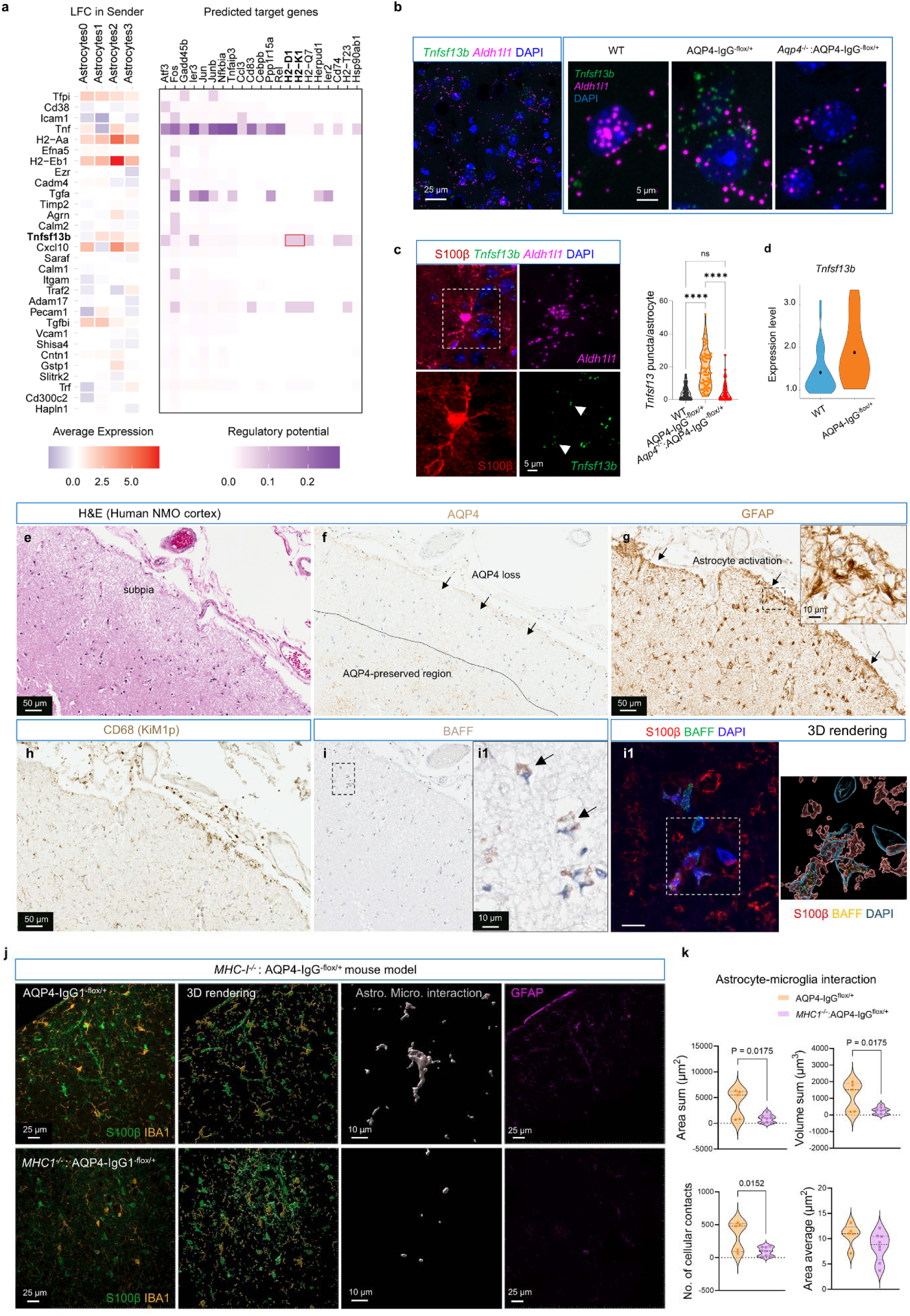
AQP4-IgG promotes astrocyte-microglia interaction via BAFF signaling **a**, Left, astrocytic ligand fold change (LFC) as sender from different subclusters; Right, NicheNet’s cell-cell communication prediction denotes the regulatory potential between astrocyte-ligands and receptors on target disease-associated microglial subcluster M5 (DAMs). b, RNAscope Multiplex Fluorescent confocal images of mouse PFCs. Left, low power field of AQP4-IgG-secretor mouse; Right. High power images of astrocytes: WT, AQP4-IgG-secretor and *Aqp4-*knockout AQP4-IgG secretor mice. *Tnfsf13b* (BAFF), *Aldh1l1* (astrocyte lineage marker), DAPI (nuclei). c, Combined immunofluorescence staining for anti-S100β (pan-astrocyte) and RNAscope detection of *Aldh1l1* and *Tnfsf13b* demonstrates astrocytic expression of these genes; Right, Quantification of T*nfsf13b*-immunoreactive puncta in astrocytes of panel b mice (*n* = 3 mice/group). Statistics, one-way ANOVA with Tukey’s multiple comparisons test. \*\*\*\**p* < 0.0001. d, Single-cell RNA sequencing showing *Tnfsf13b* gene expression in astrocytes using Violin plots. e-i, Sequential histopathologic sections of a lesion with subpial AQP4 loss in an NMO patient’s cerebral cortex. e, Subpia shows mild parenchymal inflammation (H&E stain). f, reduced subpial AQP4 immunoreactivity (immunoperoxidase-stained) in this lesion (arrows) contrasts with AQP4-preservation in the adjacent deeper region (dash line). g, Astrocyte activation in the AQP4 loss region is evidenced by intense cytoplasmic GFAP immunoreactivity (right inset). h, CD68 (KiM1p) immunostaining identifies macrophages/microglia in the subpial region. i, BAFF immunoreactivity is observed in the cytoplasm of astrocytes in regions of AQP4 loss; i1 is high magnification of S100β^+^BAFF-containing astrocytes seen in i; the second i1 (same section, restained by dual-immunofluorescence) shows S100β in red and BAFF in green; three-dimensional rendering of the S100β^+^BAFF^+^ astrocytes (right-hand box) shows intracellular BAFF in yellow. j, Confocal images with 3D rendering by Imaris shows interacting astrocytes (S100β^+^) and microglia (IBA1^+^) in PFC of AQP4-IgG^-flox/+^ and *MHCI*^-/-^: AQP4-IgG^-flox/+^ mice. GFAP upregulation by IgG binding to AQP4 is MHCI-dependent. k, Quantification of astrocyte-microglia interactions in terms of cellular contact total areas, volumes, numbers and average areas.

To determine whether AQP4-IgG directly regulates astrocytic BAFF expression, and what influence microglia might have, we cultured neonatal mouse cerebrocortical mixed glial cells and added the pathogenic mouse monoclonal AQP4-IgG_1_, LPS or IFN-γ plus TNF-α. Astrocyte cytoplasmic BAFF immunoreactivity was significantly increased in the presence of AQP4-IgG_1_, but the increase was far less in cultures depleted of microglia (Extended Data Fig. 9a-c). Immunostaining revealed BAFF receptor expression predominantly on microglia in mixed glial cultures; its expression on astrocytes was low (Extended Data Fig. 9d, e). These data indicate that astrocytic BAFF upregulation by AQP4-IgG is augmented by microglia-astrocyte interaction.

To assess the relevance of these findings to lesion evolution in an NMO patient, we examined a sublytic lesion in the supratentorial cerebral cortex of an archival autopsied NMO patient specimen. The subpial region (Fig. 6e) showed relative loss of AQP4 immunoreactivity by comparison with adjacent non-lesional tissue (Fig. 6f), accompanied by prominent astrocytic and microglial/macrophage activation (Fig. 6g, h). BAFF-immunoreactive astrocytic cells also were detected in this region (Fig. 6i). We next asked whether MHCI is involved in AQP4-IgG-induced astrocyte-microglial interaction and found significantly reduced interaction of microglia with GFAP-positive astrocytes in the PFC of AQP4-IgG-secreting mice that genetically lacked MHCI (both *H2-K1* and *H2-D1*; Fig. 6j, k). Our experimental mouse observations indicate that robust astrocyte–microglia interaction requires IgG recognition of AQP4 and implicate MHCI as a mediator of glial crosstalk.

### Microglial MHC class I mediates astrocytic BAFF-induced neuronal hyperactivity

To investigate the transcriptomic-predicted involvement of MHCI in neuronal hyperactivity and anxiety behavior, we performed *in vivo* two-photon imaging analyses on the PFC of *MHCI*^-/-^: AQP4-IgG^-flox/+^ mice. These data revealed that calcium firing activity in PFC neurons of mice exposed to parenchymal AQP4-IgG for 28 days was significantly reduced in the absence of MHCI (Fig. 7a-c and Supplementary Movie 6). Furthermore, the *MHCI*^-/-^:AQP4-IgG^-flox/+^ mice spent significantly more time in the open arms during the EPM test (Fig. 7d, e), indicating that *MHC-I* deficiency ameliorates anxiety-like behavior in this transgenic NMO mouse model.

**Figure 7.**
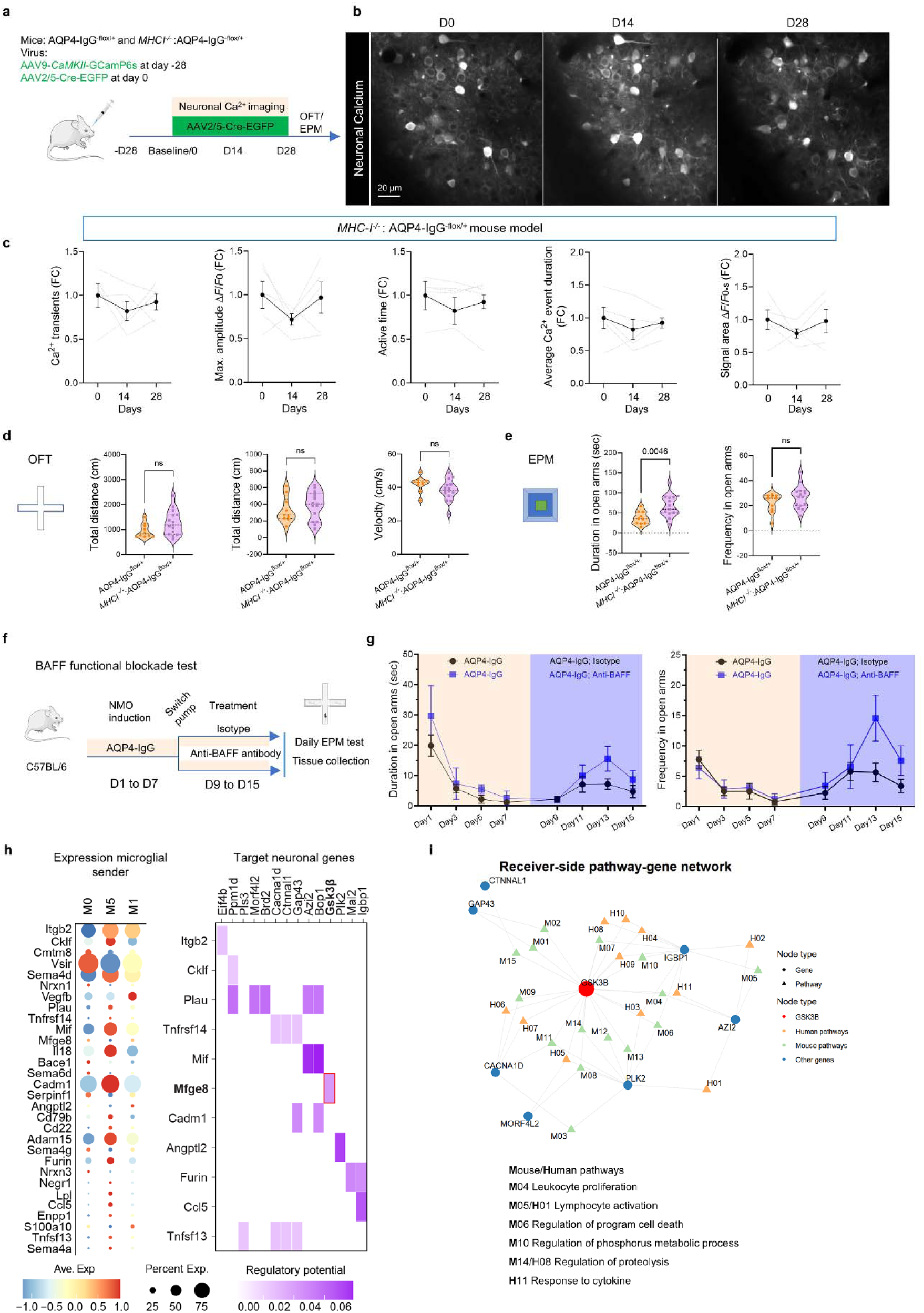
Microglial MHC class I mediates astrocytic BAFF-induced neuronal hyperactivity **a**, Experimental design. *In vivo* two-photon imaging of neuronal Ca^2+^ activity in AQP4-IgG^-flox/+^ and *MHCI*^-/-^: AQP4-IgG^-flox/+^ mice. AAV9-*CaMKII*-GCaMP6s was injected into the parenchyma of one PFC on Day −28; AQP4-IgG synthesis/secretion was induced on Day 0 by injecting AAV2/5-Cre-EGFP (*i.c.v.).* Separate experimental groups were set up to test by OFT and EPM on day 28. b, Representative two-photon images of prefrontal neuronal Ca^2+^ activity in a serially monitored set of neurons. c, Progressive quantification of Ca^2+^ transients, maximal amplitude of Ca2^+^, active time (firing) and average Ca^2+^ event duration, signal area in *MHCI*^-/-^: AQP4-IgG^-flox/+^ mice after induction of AQP4-IgG secretion. FC = fold change. d, e, Results for OFT (d) and EPM test (e) on day 28, AQP4-IgG^-flox/+^ mice, *n* = 10; *MHCI*^-/-^: AQP4-IgG^-flox/+^ mice, *n* = 15. f, Experimental design. Passive transfer model of NMO induction: Pathogenic mouse monoclonal AQP4-IgG_1_ (mECD-m21) infused into a lateral ventricle via Alzet pump for 7 days. Treatment period: AQP4-IgG_1_ infusion combined with BAFF-neutralizing IgG or isotype control IgG for 7 days (D9 to D15). g, Duration and frequency of mice residing in the open arms were recorded by daily EPM test. *N* = 8 mice/group h, Left, Dot plot showing the expression and proportion of sender genes within microglial subclusters; Right, NicheNet cell-cell communication analysis predicts the regulatory potential of microglia-derived ligands on target genes in glutamatergic neurons. i, Receiver-side gene networks analysis based on predicted ligand–target gene pairs and their associated signaling pathways in h.

To investigate the implied BAFF pathway importance in mediating AQP4-IgG-induced anxiety behavior, we tested the effect of BAFF-neutralizing antibody on neuronal activity, anxiety behavior and reactive gliosis. To abbreviate the experimental time course, we continuously infused exogenous pathogenic monoclonal AQP4-IgG1 into the lateral ventricle of non-AQP4-IgG-floxed mice for 7 days. At that point, those mice spent less time in the open arms of the EMP test compared to mice infused with control mouse IgG (Fig. 7f). Switching the infusion pumps to co-deliver a BAFF-neutralizing antibody with the pathogenic AQP4-IgG significantly increased the time mice spent in the open arms (Fig. 7g). BAFF neutralization also reduced astrocyte–microglia interactions and neuronal hyperactivity (Extended Data Fig. 10a, b). These findings indicate that the AQP4-IgG-induced astrocytic secretion of BAFF activates BAFF receptors on microglia to initiate anxiety-like behavior. Therefore, inhibition of BAFF signaling within the CNS holds therapeutic potential for alleviating gliopathy and neuronal hyperactivity in at least some IgG-induced human autoimmune encephalopathies.

Additional microglia–neuron interactions predicted by NicheNet analysis (with disease-associated microglia [cluster 5] as sender cells and glutamatergic neurons as receiver cells) identified 11 microglial-derived sender genes, including TNF superfamily genes, *Tnfrsf14*, *Tnfsf13*, chemotactic and immune-regulatory genes, *Cklf*, *Ccl5, Itgb2*, cell migration and adhesion *Plau*, *Mif*, *Cadm1*, cell activation and phagocytosis *Angptl2*, *Furin*, Mfge8. Those microglial molecules regulate glutamatergic neuronal receiver genes, such as *Eif4b*, *Ppm1d*, *Pls3*, *Morf4l2*, *Brd2*, *Ctnnal1*, *Gap43*, *Azi2*, *Bop1*, *Gsk3*β, *Pik2*, *Mal2*, *Igbp1* (Fig. 7h). Immunostaining confirmed phosphorylated Gsk3β (Ser9) in excitatory neurons within the PFC of mice secreting AQP4-IgG into CSF (Extended Data Fig. 11). This predictive analysis suggests that Gsk3β signaling in excitatory neurons may act downstream in astrocyte-microglia-derived pathways, including BAFF and interferon signaling.

## Discussion

The new mouse model of CNS autoimmunity we describe identifies a previously unrecognized neuroimmune mechanism linking astrocyte–microglia crosstalk to neuronal dysfunction and neuropsychiatric manifestations. Recapitulation of sublytic CNS responses to endogenously secreted AQP4-IgG in a minimally invasive transgenic model of NMO enables investigation of early steps in disease evolution and definition of mechanistic cellular interactions underlying neurological dysfunction ^18^. Longitudinal fiber photometry analyses and *in vivo* two-photon calcium imaging revealed progressive astrocyte–microglia interactions in the prefrontal cortex that give rise to neuronal hyperactivity. Mechanistically, we showed that binding of intrathecally-synthesized autoantibody to astrocytic AQP4 in the prefrontal cortex upregulates secretion of BAFF which signals via microglial BAFF receptors to promote neuronal hyperactivity, which manifests as anxiety-like behavior. Our findings defined a BAFF–microglia–MHCI signaling axis linking AQP4-IgG-mediated astrocyte perturbation to neuronal dysfunction and neuropsychiatric abnormalities. More broadly, our study identifies glial cross-talk as a mechanism through which autoimmune perturbation of astrocytes alters neuronal function and behavior prior to irreversible CNS tissue destruction.

### Astrocytic BAFF augments pathogenic microglial responses

Astrocytes are the primary target of AQP4-IgG in NMO, yet the molecular and cellular events that follow autoantibody binding and precede astrocyte destruction by influx of circulating complement proteins are incompletely understood ^19,20^. Interpretative immunohistochemical analyses of NMO patients’ CNS tissues have documented sublytic astrocytopathy, with and without AQP4 internalization, as an early event in the evolving NMO lesion ^6^. Earlier experimental studies have recognized astrocyte-microglia interaction as a critical step in impairing neuronal function ^14,21^. However, molecular signals influencing neuronal hyperactivity have remained unclear. Application of NicheNet cell–cell communication analysis to our sc-RNA-seq database revealed upregulation of the BAFF-encoding *Tnfsf13b* gene in an astrocyte subcluster. Consistent with the translational relevance of findings in our mouse model, cortical lesions in an NMO patient exhibited punctate cytoplasmic BAFF immunoreactivity in sublytic astrocytes that lacked surface AQP4.

The BAFF cytokine is recognized primarily as a myeloid cell product essential for B-cell activation, differentiation and survival ^22^. Elevated levels of BAFF have been reported in serum of SLE patients (together with genomic *Tnfsf13b* variants) ^23^ and in both cerebrospinal fluid ^24^ and brain tissue of patients with immune-mediated neurological diseases ^25^. Upregulation of BAFF (encoded by *Tnfsf13b* gene) and APRIL (encoded by *Tnfsf13* gene) were reported in a study of cerebrospinal fluid ^26^ and lesional astrocytes of MS patients ^27^. However, the cellular source of CNS BAFF was not identified nor was BAFF assigned a role in astrocyte-microglia signaling. A unique finding in our present study is that astrocytic BAFF apparently drives downstream neuropsychiatric events in NMO.

GO pathway analysis of disease-associated microglia in our mouse model revealed enrichment of Type I interferon (IFN) and immune response pathways. Type I INFs (IFN-α and IFN-β) are known inducers of BAFF in myeloid cells ^28,29^. It is conceivable that a microglial type I IFN augments BAFF production by astrocytes in a feedback loop sustaining astrocyte-microglia interaction. Our BAFF-BAFF receptor observation extends previously documented astrocyte-microglia interactions via C3a-C3a receptor ^14,29^, IL-33-ST2 ^30^, PD-L1-PD1 ^31^, Wnt-Wnt receptor ^32^ and others ^33^ under physiological and immunopathological conditions. Our demonstration that blockade of BAFF signaling alleviates anxiety-like behavior in a mouse model of IgG-initiated neurological autoimmunity exemplifies therapeutic interception of astrocytic-microglia crosstalk that, in this case, contributes to neuropsychiatric disturbance.

### Microglial MHC class I contribution to neuronal hyperactivity

The recognized role of MHCI molecules in regulating neuronal development, synaptic plasticity and neuronal excitability, potentially involves engulfment, shielding or other microglia–neuron interaction ^34–36^. Although MHC-associated genetic variation has been linked to susceptibility to AQP4-IgG-positive NMO ^37,38^, the functional contribution of MHCI to neuronal dysfunction in this disease remains poorly understood, beyond antigen presentation function.

Our transcriptomic analyses of disease associated microglia revealed upregulation of classical MHCI genes, *H2-K1*, *H2-D1*, and proinflammatory transcriptional changes, and predicted interactions with excitatory neurons. These findings suggest that microglial MHCI molecules might contribute to the altered neuronal activity. Our finding that genetic deficiency of MHCI attenuates AQP4-IgG-induced prefrontal cortical neuronal hyperactivity and anxiety-like behavior, substantiates MHCI being a contributor to the observed neuropsychiatric phenotype, albeit by unknown mechanism. The demonstration by Shatz and colleagues that neuronal Qa-1 plays a developmental role in regulating cortical plasticity through microglial CD94/NKG2 receptors ^39^ provides a precedent for MHC class I–dependent neuron–microglia communication. The paucity of CD8^+^ T cell infiltration observed in the prefrontal cortex in this mouse model, and in NMO patient CNS lesions ^3^, argues against T cell relevance in the context of our MHCI findings but the question merits future investigation ^36^. Regardless of mechanism, our findings in this model of IgG-mediated neurological autoimmunity identify a novel pathway through which glial immune signaling can modify neuronal function to yield neuropsychiatric outcomes.

### Therapeutic implications for NMO-associated neuronal and behavioral dysfunction

Peripheral BAFF-blocking therapies targeting B cell proliferation and maturation are effective for systemic autoimmune diseases mediated by circulating IgG and immune complexes, like systemic lupus erythematosus ^40–42^. A recent clinical trial in NMO patients demonstrated that neutralization of circulating neutrophil-derived BAFF by monoclonal anti-BAFF IgG (belimumab) reduced serum AQP4-IgG levels and clinical relapses ^43^. Our findings suggest a distinctive therapeutic rationale for targeting BAFF signaling within the CNS: interception of pathogenic communication between IgG-perturbed astrocytes and microglia. The observation that BAFF pathway inhibition attenuates neuronal hyperactivity and anxiety-like behavior raises the possibility that treatment directed at CNS-derived BAFF could influence neurological function independently of its effects on peripheral B-cell responses. It remains to be determined whether systemically administered BAFF blockade can sufficiently engage this CNS pathway.

Anxiety and other neuropsychiatric symptoms contribute to the burden of NMO but are not fully explained by the focal neurological deficits associated with inflammatory lesions ^19,44,45^. Our observations suggest that astrocyte-directed autoimmunity can alter prefrontal cortical neuronal activity and produce anxiety-like behavior through mechanisms that do not involve tissue destruction. The attenuation of anxiety-like behavior following disruption of glial signaling or MHCI-dependent responses is consistent with at least some neurobehavioral manifestations of NMO arising from functional disturbances in neuronal circuits that may be modifiable pharmacologically.

Collectively, our findings identify an autoantibody-initiated astrocyte–microglial interaction mediated by astroglial BAFF that contributes to prefrontal cortical neuronal hyperactivity and anxiety-like behavior. By linking astrocyte perturbation to microglial immune responses and altered neuronal function, this work provides a framework for understanding how an IgG-mediated CNS disorder can produce a neuropsychiatric outcome. Pharmacological targeting of pathological glial communication offers a complementary strategy for mitigating neuronal dysfunction in a variety of encephalopathies and neuropsychiatric disorders.

## Limitation

Despite establishing a pathogenic role for microglial MHCI-dependent neuronal communication in NMO, several mechanistic questions remain unresolved. First, the cell-autonomous contribution of microglial MHCI might be validated using microglia-specific conditional *H2-D1* ^46^ and/or *H2-K1* ^47^ knockout models. Because IFITM3 is an important regulator of MHCI expression ^48^, further studies are needed to determine how type I IFN signaling modulates MHCI-dependent immunoregulatory mechanisms in autoimmune disease. Second, the mechanisms underlying AQP4-IgG–induced BAFF expression in astrocytes are also unclear. Astrocyte-targeted conditional BAFF deletion should establish the causal contribution of astrocyte-derived BAFF to microglial activation, neuronal hyperactivity, and anxiety-like behavior. Third, how astrocyte-derived BAFF engages the MHCI-associated microglial program. The molecular mediators connecting BAFF receptor activation to MHCI regulation, and those linking microglial MHCI to neuronal activity, remain to be defined. Resolving these steps will help establish whether MHCI functions as an effector of microglia–neuron communication or reflects a broader pathogenic microglial state. Third, the mechanisms linking microglial MHC-I to altered excitatory synaptic function and neuronal activity remain unclear. Although communication analysis nominated neuronal Gsk3β as a candidate response gene and phosphorylated GSK3β was detected in prefrontal excitatory neurons after AQP4-IgG exposure, these findings do not establish whether GSK3β is activated or inhibited or whether it mediates MHC-I-dependent hyperactivity. Functional studies are needed to clarify this pathway and determine whether inhibitory circuit changes contribute to microglia-mediated neuronal dysfunction. Finally, astrocytes may regulate neuronal activity and circuitry through mechanisms independent of their effects on microglia. Future studies might investigate direct astrocyte–neuron interactions in NMO. Addressing these questions will further define the neuroimmune mechanisms underlying NMO pathogenesis and may reveal additional therapeutic targets for other IgG-mediated neurological and neuropsychiatric disorders.

## Acknowledgments

We thank Husheng Ding PhD for IgG preparation, members of Mayo Clinic Genomic Core and Imaging Core (Xianfeng Chen PhD, Julie Lau MS, Alex Anwar PhD, Duane Deal, Karl Franke PhD), Doo-Sup Choi PhD and Sun Choi (Animal Behavior Facility), and Aivi T. Nguyen MD, Mark Maynes, Marina Maynes PhD, Na Wang PhD, John Henle PhD and Yu Luo (University of Cincinnati) for much appreciated advice and discussion and Baochao Fan MS (Guangzhou University of Chinese Medicine) for assistance with scRNA-seq data analysis.

## Methods

### Mice

We used adult male and female C57BL/6J background mice (JAX: 000664) at age 2–3-months and neonatal pups (Postnatal days 0-3); *AQP4-*null mice were generated in the Lennon laboratory. *Cx3cr1*^GFP/GFP^ (B6.129P2(Cg)-*Cx3cr1^tm1Litt^*/J, stock no. 005582), *Aldh1l1*^CreERT2^ (JAX: 031008), human ubiquitin C (UBC) ^CreERT2^ (007001), tdTomato^fl/fl^ (Ai14, JAX: 007914) mice were obtained from the Jackson Laboratory. *MHC class I* knockout mice were provided by Dr. Aaron Johnson (Mayo Clinic Rochester). *Foxj1-*Cre mouse line was provided by Drs. Yong Zhang and Michael J. Holtzman (Washington University). *Aldh1l1*^CreER/CreER^:tdTomato^fl/fl^ mice were crossed with *Cx3cr1*^GFP/GFP^ to generate *Aldh1l1*^CreER/+^:tdTomato^fl/+^:*Cx3cr1*^GFP/+^ mice. Transgenic mouse genotypes were confirmed by PCR (Transnetyx). *UBC*^CreERT2^ and *Aldh1l1*^CreERT2^ mice received four intraperitoneal (i.p.) injections of tamoxifen (Sigma, T5648) diluted in corn oil 4 weeks before the experiment. Neuronal calcium signaling was imaged in indicated mice by injecting AAV9-*CaMKII*-GCaMP6s into the prefrontal cortical parenchyma. Astrocytes and microglia were visualized in *Cx3cr1*^GFP/+^ mice by injecting AAV9-GfaABC1D-tdTomato into the PFC. To ablate microglia pharmacologically, mice were fed, for 7 or 9 weeks, chow containing csf1 receptor inhibitor, PLX3397 (600 mg/kg, Chemgood, catalog no. C-1271). Mice were group-housed on a 12-h light/dark cycle in a temperature- and humidity-controlled room. Animal procedures and protocols were approved by the Mayo Clinic Institutional Animal Care and Use Committee (IACUC protocol no. 2909-17) and were performed in accordance with the National Institutes of Health (NIH) Guide for the Care and Use of Laboratory Animals.

### Generation of AQP4-IgG_1_^-flox^ mice

A hybridoma-derived DNA encoding a pathogenic non-complement-activating mouse IgG_1_ autoantibody specific for the AQP4 extracellular domain (clone mECD, isotype, IgG_1_κ, AQP4-m21, Lennon lab) ^13^ was used as cDNA source to generate a cell type-specific and inducible AQP4-IgG_1_-secreting mouse. A knock-in strategy targeted the ROSA26 locus with a vector system containing a *loxp*-flanked 5×STOP cassette to prevent the IgG transcription, CMV-IE enhancer/chicken beta-actin/rabbit beta-globin hybrid promoter (CAG) promoter, mouse anti-human AQP4-IgG_1_ cDNA and Poly A, A Furin-GSG-2A self-processing FMDV peptide facilitates efficient self-assembly to form a functional antibody ^49^. Fragment A (synthetic, digested with AscI and EcoRV) were ligated into mROSA-KI-12p vector (5×STOP) vector to form targeting vector. Plasmid constructs were confirmed by both restriction enzyme digestion and by functional testing of vector-transfected HEK293 cells supernates from for secreted pathogenic IgG by flow cytometry using AQP4-transfected indicator cells ^50^. The verified plasmids were electroporated into mouse zygotes, individual clones were screened for homologous recombination, and positive clones were confirmed by Southern blotting. Selected zygotes, verified by karyotyping, were injected into C57BL/6N mouse blastocysts to generate AQP4-IgG_1_ knock-in mice. Cas9/sgRNA plasmid construction, targeting vector construction zygote microinjection and founder genotyping were performed by Biocytogen (Beijing, China). The founder mice carrying AQP4-IgG_1_ cDNA were identified as inducible AQP4-IgG_1_ mice (named AQP4-IgG_1_^-flox/+^ or AQP4-IgG_1_^-flox/flox^ mice). To verify functional AQP4-IgG_1_ production, AQP4-IgG_1_ mice were crossed with human ubiquitin C (UBC) driven Cre recombinase mice (Strain #007001) or an AAV2/5-Cre-EGFP virus was injected into the lateral ventricle (choroid epithelium tropism).

### AQP4-IgG purification

Mouse monoclonal AQP4-IgG_1_κ (extracellular domain-reactive, mECD-m21) and AQP4-IgG3κ (cytoplasmic domain-reactive, mCCD-m5) were purified on protein G-agarose from pools of hybridoma-secreted athymic nude mouse ascites. IgG was eluted from washed protein G beads in 0.1 M acetic acid, neutralized, dialyzed against PBS and concentrated using Centricon YM-3 filter devices (Millipore). IgG concentrations were determined by BCA protein kit.

### Quantitation of AQP4-IgG in serum and cerebrospinal fluid by flow cytometry

We used a bicistronic system to transiently transfect HEK293 indicator cells to express AQP4 on the plasma membrane and GFP in the cytosol ^51^. Serially diluted serum and cerebrospinal fluid were incubated with GFP-AQP4-HEK293 cells for 2 hrs at 4 °C. Cells were washed, maintained at 4 °C in the dark with Alexa-Fluor 594-labeled anti-mouse IgG (1:500) for 30 mins washed again and analyzed by flow cytometry. Antibody titers were determined by comparing the percentages of GFP^+^/Alexa-Fluor 594 positive cells and GFP^+^/Alexa-Fluor 594 negative cells. Extracellular domain-reactive AQP4-IgG_1_-m21 (mECD) and C-terminal cytoplasmic domain-reactive AQP4-IgG-m5 (mCCD) were used as positive- and negative-control IgGs, respectively.

### Primary glial cultures from neonatal mice

Mixed glial cultures were prepared from neonatal mouse cerebral cortices, as previously described (JCI paper). Microglia were depleted, 5 weeks after initial plating, by adding, for 72 hrs, growth medium (DMEM supplemented with 10% fetal calf serum, sodium pyruvate, glutamine and antibiotics) containing Clodrosome (100 μg mL^-1^; Encapsula Nano Sciences LLC). Depletion efficacy was confirmed by immunostaining with guinea pig anti-IBA1 IgG (Synaptic Systems; no. 234 308). Control glial cultures were activated by adding, for 48 hrs before study, 300 ng mL^-1^ Lipopolysaccharide (LPS; 300 ng mL⁻¹; Sigma, L2880) or IFN-γ (300 U mL⁻¹; Gibco, 315-05) plus TNF-α (25 ng mL⁻¹; Gibco, 315-01A), diluted in DMEM (Gibco™, 11965-084) containing 1% penicillin/streptomycin. For immunofluorescence experiments, astrocytes were plated onto glass coverslips coated with poly-D-lysine and laminin (Corning BioCoat; 354087), post-fixed for 15 min in 4% paraformaldehyde, washed, permeabilized in PBS containing 0.02% Triton X-100 for 5 min, and blocked for 30 min with 3% donkey serum. Cells were exposed to primary antibodies at 4 for 16 h, washed with PBS, then exposed to Alexa Fluor–conjugated secondary antibodies for 2 h at room temperature. Coverslips were mounted on glass slides in DAPI Fluoromount-G (Southern Biotech) and imaged on a Zeiss LSM 980 confocal microscope. Primary antibodies were mouse anti-GFAP (Abcam; ab4648, 1:1,000), rabbit anti-AQP4 (Sigma; A5971, 1:500), guinea pig anti-IBA1 (Synaptic Systems; no. 234 308), and rat anti-mouse BAFF (R&D Systems; MAB13571, 1:200). Alexa Fluor–conjugated secondary antibodies were added (at 1:500 dilution in PBS) without permeabilization: donkey anti-mouse IgG 647, donkey anti-rabbit IgG 488, donkey anti-guinea pig IgG Cy3, and donkey anti-rat IgG 594. Data represent cells (*n*) from multiple independent experiments.

### Human research participants

Brain tissues from patients with AQP4-IgG seropositive NMO were obtained from existing archival collections (with approval of the Mayo Clinic Institutional Review Board, IRB#2067-99) and de-identified prior to analysis.

### Chronic cranial window, cannula implantation and viral delivery

With heads fixed on a stereotaxic alignment system, mice were anesthetized with isoflurane (3% induction; 1.5% maintenance; body temperature maintained using a heating pad) and scalps were disinfected with betadine, 70% ethanol, and 3% hydrogen peroxide. A 5-mm cranial window was created by dental drill over the prefrontal cortex (window center: at anteroposterior (AP), +1.50 mm; mediolateral (ML), +0.96 mm) and virus (AAV9-*CaMKII*-GCaMP6s-WPRE-SV40; titer: 1.0 × 10^12^ vg mL^-1^; Addgene, 107790) was injected (via 5 µL-Hamilton syringe connected to a fine glass pipette) through the intact dura mater (kept moist with sterile PBS) into layer II/III of the prefrontal cortex (AP: 1.8 mm; ML: 1.0 mm; dorsoventral: −0.2-0.3 mm). UseUse of *Cx3cr1*^GFP/+^ transgenic mice and a 1:1 mixture of AAV9-GfabC1D-tdTomato (1.0 × 10^11^ vg mL^-1^; BrainVTA) and AAV9-*CaMKII*-GCaMP6s (1.0 × 10^12^ vg mL^-1^; Addgene, 107790) viruses enabled simultaneousenabled study of astrocyte-microglia interactions and neuronal calcium signaling events. A total volume of 300 nL was delivered,40 nL min^-1^ split between DV −0.3 mm (200 nL) and −0.2 mm (100 nL), with a 10-min interval. A 5-mm glass coverslip placed over the cranial window was sealed with dental cement (Tetric EvoFlow). The skull, excluding the window region, was covered with iBond Total Etch (Kulzer) followed by dental cement, then cured with a LED blue light (>10 sec). A cannula was implanted into the right lateral ventricle at 20° angle (coordinates: −2.54 mm AP, +3.0 mm ML, and −3.25 mm dorsoventral [DV]). The cannula was left exposed by attaching a four-head bar (NeuroTar) over the cranial window using LED-curing dental adhesive.

To induce AQP4-IgG_1_ synthesis and secretion by the choroid plexus, we delivered 6 µL of AAV2/5-CAG-Cre-EGFP-WPRE-hGH-polyA (titer: 2.0 × 10¹ vg mL⁻¹; BrainVTA, pT3668) via the lateral ventricle cannula into anesthetized AQP4-IgG_1_ transgenic mice, 4 weeks after craniotomy.

### Fiber photometry, cannula implantation and viral delivery

For optic fiber photometry recording, AAV9-*CaMKII*-GCaMP6s (1.0 × 10^12^ vg mL^-1^; Addgene, 107790) were injected unilaterally into a medial prefrontal cortex (AP: +1.95 mm; ML: +0.3 mm; DV: −2.03 mm), total 400 nL at 40 nL min^-1^. Following viral delivery, a 200-µm optic fiber was implanted 200 µm above the viral injection site ^52^. A cannula was then placed in the ipsilateral lateral ventricle (AP: +0.7 mm; ML: +2.01 mm; DV: −2.25 mm) and rightward angled at 20°. Optic fiber, cannula and exposed skull were secured and sealed with dental cement. After recovery from anesthesia under a heating lamp, mice were rested 2 weeks for GCaMP6s expression before baseline behavioral or recording. AQP4-IgG_1_ production was then induced in the choroid plexus via canula delivery of AAV2/5-CAG-Cre-EGFP (BrainVTA, pT3668).

### *In vivo* two-photon imaging and data analysis

GFP (microglia), tdTomato (astrocytes), and GCaMP6s (neuronal calcium) signals were acquired under awake conditions using a two-photon microscope equipped with a Mai Tai DeepSee laser (Spectra Physics) and a 16× water-immersion objective (Nikon; NA 0.8), with excitation tuned to 940 nm.

For neuronal calcium imaging, single-plane imaging (3× or 5× digital zoom) was performed for 15 or 30 min at 1 Hz with a spatial resolution of 512 × 512 pixels. For astrocyte–microglia interaction experiments, Z-stack time-lapse imaging of the prefrontal cortex was conducted for 30 min (7× zoom, 1 loop min⁻¹, 1,024 × 1,024-pixel resolution). For microglial dynamics, Z-stack serial images consisting of 11 optical sections (2 μm step size; 1,024 × 1,024-pixel resolution) were acquired at 1-min intervals. Chronic imaging was initiated 4 weeks after surgery to allow complete window stabilization. During the fourth post-surgical week, mice were habituated to head fixation on an air-lifted mobile cage (NeuroTar) for 30 min per day over 3 consecutive days. Imaging in the prefrontal cortex was performed at depths of 200 μm below the brain surface (astrocyte and microglia imaging) and 150–200 μm (combined astrocyte, microglia, and neuronal calcium imaging). Time-serial and Z-stack images were corrected for focal plane displacement using TurboReg and StackReg in ImageJ (NIH, https://imagej.nih.gov/ij/). To quantify neuronal calcium activity, an average-intensity image from baseline recordings was used to define regions of interest (ROIs). Neuronal somata were manually delineated as candidate ROIs for fluorescence analysis. Mean fluorescence intensity values were extracted and calculated as relative changes (Δ*F*/*F*). Baseline recording (*F*_0_) was defined as values below the 25^th^ percentile of the entire recording, as previously detailed ^34^. Astrocyte-microglia interaction was quantified by measuring contact area from co-localization analyses of the maximum Z-projections of astrocytes and microglia.

### *In vivo* fiber photometry and data analysis

Calcium signals in medial PFC (mPFC) were recorded using fiber photometry system (Inper Ltd. China). GCaMP6s expression in excitatory neurons was excited with a 470 nm LED light, and fluorescence signals were acquired at a sample rate of 30 Hz, exposure time 10 ms. Excitation light power was approximately 40 μW at 470 nm and 20 μW at 410 nm. Both wild-type control mice and AQP4-IgG_1_–induced mice underwent baseline calcium recordings 2 weeks after surgery, with subsequent recordings on days 14 and 28 after AAV2/5-CAG-Cre-EGFP delivery. For microglia ablation experiments, mPFC neuronal calcium signals were recorded from a separate cohort of AQP4-IgG–induced mice after 7 weeks of PLX-chow feeding; recordings were repeated 2 weeks after renewing control chow diet. Each recording session lasted 30 min and was preceded by 30-minutes’ acclimation in the recording cage to allow environmental adaptation. Data were analyzed using Inper Plot software (Inper Ltd., China). The fluorescence signal obtained with 410-nm excitation was used to correct for motion artifacts and background autofluorescence (corrected fluorescence traces were obtained by subtracting the fitted 410-nm signal from the 470-nm signal). Relative changes in calcium-activity were quantified as Δ*F*/*F* = (*F*−*F*_0_)/*F*_0_, where *F*_0_ represents the 25th percentile of the baseline fluorescence signal. Δ*F*/*F* values > 0.05 were considered spike events. Neuronal activity was quantified using the maximum Δ*F*/*F* amplitude, total active time, and average Ca²⁺ event duration.

### Single-cell RNA-seq data processing and analysis

Single cell preparation was performed as previously described with slightly modification ^53,54^. Mice were transcardially perfused with pre-cold PBS and prefrontal cortex regions were quickly dissected and enzymatically digested using the Adult Brain Dissociation Kit (Miltenyi Biotec, 130-107-677) in the gentleMACS Octo Dissociator with heaters (Miltenyi Biotec) using program 37C_ABDK_01. The cell suspension was then transferred to prechilled 50 mL tubes and passed through a pre-wet (with HBSS) 70 μm MACS SmartStrainer. Instead of using the Debris Removal Solution in this kit, debris and myeline were removed using a modified pre-cold Percoll gradient ^55^. Cell pellets were resuspended in 10 mL in total of ice-cold 40% Percoll (Sigma) diluted in HBSS and then spun for 30 min at 500g with no acceleration and braking. The single cell pellet at the bottom of 15 mL tube and the Percoll and myeline were then removed by vacuum suction. All samples were then resuspended in 500 μL of ice-cold sterile Ca/Mg/BSA/EDTA-free 1 × PBS after washing with 12 mL ice-cold HBSS at 300g for 5 min at 4. Single cells were immediately submitted to the Mayo Clinic Genome Analysis Core for Single Cell partitioning. Cells were counted and assessed for viability using a Vi-Cell XR Cell Viability Analyzer (Beckman Coulter, Indianapolis, IN). Samples were prepared according to the instructions for the Chromium Next GEM Single Cell 3’ Kit v3.1 (10× Genomics, Pleasanton, CA) with a target recovery of 10,000 cells. Following GEM generation, reverse transcription, GEM dissolution, and cDNA cleanup were performed. The resulting barcoded cDNA was used to generate 3′ gene expression libraries. During library construction, standard Illumina sequencing primers and a unique i7 Sample index (Dual Index TT Set A; 10× Genomics) were added to each library. cDNA pools and final libraries were quantified using Qubit fluorometry (ThermoFisher Scientific, Waltham, MA) and assessed using an Agilent Bioanalyzer (Agilent Technologies, Santa Clara, CA).

Gene expression libraries were sequenced to a minimum depth of 50,000 read pairs per cell on an Illumina’s standard protocol for the Illumina NovaSeq 6000 and S4 flow cell. The flow cell was sequenced in a 2 × 100 bp paired-end format using the NovaSeq S4 sequencing kit and NovaSeq Control Software v1.8.0. Base calling was performed using Illumina’s RTA 3.4.4. Raw FASTQ files were processed with Cell Ranger v7 (10× Genomics), including demultiplexing, alignment to the mm10 genome, annotation, and generation of a gene expression matrix ^56^. The resulting count matrices were imported into Seurat v5 for downstream analysis ^57^. Quality control filtering excluded cells with > 12% mitochondrial transcripts, fewer than 500 or more than 25,000 total UMI counts, or fewer than 1,300 or more than 6,500 detected genes. Cell-level metadata, including Mouse ID, Condition, and Sex, were annotated for each sample. Following quality control, data were normalized using SCTransform (variable.features.n = 6000, scaling and centering enabled, UMI correction applied) and subjected to principal component analysis (PCA). Samples were integrated using Harmony to correct for batch effects ^57^. Clustering was performed using Seurat’s FindClusters function (resolution = 1), and Uniform Manifold Approximation and Projection (UMAP) was used for visualization. Differential expression analysis was performed using Seurat’s standard workflow. Downstream analyses included pathway enrichment using Single Cell Pathway Analysis (SCPA) package ^56^, RNA velocity analysis using scVelo ^58^ and cell–cell communication analysis using NicheNet v2^17^.

### Immunostaining of mouse brain tissue

Mouse brains were collected following transcardial perfusion with chilled PBS, fixed in 10% formalin for 24 hrs, then dehydrated at 4 in 30% sucrose/PBS (72 hrs to 1 week). Fixed tissues (embedded in OCT compound and stored at −80) were cryosectioned (15 μm thickness; Leica cryostat) and mounted on Superfrost Plus Gold slides or sectioned at 35 μm and stored in glycol/glycerol cryoprotectant at −20. Immunofluorescence staining was performed following blocking and permeabilization in PBS containing 5% BSA and 1% Triton-100 (Sigma), 30 mins at room temperature. Sections were incubated with primary IgG probes overnight at 4, washed 5 min, once in PBST and twice in PBS, then incubated with appropriate fluorophore-conjugated anti-species IgG (2 hrs, room temperature). Sections were mounted and coverslipped with Fluoromount-G (SouthernBiotech) containing DAPI. Single-plane images or Z-stack serial images (2,048 × 2,048 pixel-resolution) were acquired from the prefrontal cortex using a Zeiss LSM 980 confocal microscope. Primary antibodies: mouse anti-AQP1 (sc-32737, clone: 1/22; 1: 200), goat anti-GFP (R&D, AF4240, 1: 1,000), chicken anti-GFP (Abcam, ab13970; 1:500), goat anti-CD31 (R&D, AF3628; goat, 1:500), rat anti-mouse CD206 (BIO-RAD, MCA2235; 1:500), rabbit anti-Collagen I + Collagen III antibody (Abcam, ab34710; 1: 200), mouse-anti-GFAP (Cell signaling, clone: GA5; 1: 1,000), rabbit anti-IBA1 (Abcam, ab178846, clone: EPR16588, 1:500), goat anti-IBA1 (Wako, 011-27991; 1:500), guinea pig anti-IBA1 (Synaptic Systems; 234 308, clone Gp311H9, 1:1,000), rabbit anti-AQP4 (Sigma, A5971; 1: 500), rabbit anti-S100β (Abcam, ab52642, clone: EP1576Y, 1:300).

### Histochemistry

An archival block of cerebral cortex from an autopsied NMO patient was subjected to neuropathological evaluation, as previously detailed ^6^. Formalin-fixed, paraffin-embedded (FFPE) tissue sections (5 μm thick) were stained with hematoxylin and eosin (H&E). Immunohistochemistry was performed using a horseradish peroxidase (HRP)–based detection system with 3,3′-diaminobenzidine (DAB) as the brown chromogen. Primary antibodies included mouse anti-human BAFF/BLyS/TNFSF13B (Novus Biologicals; catalog no. MAB1242; 1:1,000), rabbit polyclonal anti-AQP4 (Sigma-Aldrich; catalog no. A5971; 1:250), anti-GFAP (Dako; 1:100), and mouse monoclonal KiM1P, a pan-microglial/macrophage marker (gift from Dr. Wolfgang Brück, University Medical Center Göttingen, Göttingen, Germany; 1:5,000). Stained slides were digitized at ×20 magnification using a Grundium Ocus® 40 scanner.

### Imaris rendering

Three-dimensional rendering and quantification of astrocyte–microglia interactions were performed using Imaris software (v11.0; Oxford Instruments) with the Surface module (https://imaris.oxinst.com/versions/10). Surface transparency was systematically adjusted to improve visualization and spatial resolution of cell–cell contact regions. Z-stack images of astrocytes and microglia were acquired by a Zeiss LSM 980 confocal microscope with a 63× objective (oil, NA:1.4) and a 0.5 μm step size.

### Microglial Sholl analysis

Sholl analysis of microglial morphology was performed on 40-µm-thick brain sections immunoassayed for IBA1. Z-projected images were first segmented using the Trainable Weka Segmentation plugin in ImageJ. For quantification of process complexity, concentric spheres were centered on the soma with radii increasing in 0.5-µm increments starting from 6 µm. The number of process intersections at each radius was calculated using the *Sholl Intersections* module in Imaris.

### Brain tissue collection and RNAscope assay

Coronal frozen sections of prefrontal cortex, 15 μm thick, were post-fixed in formalin for RNAscope staining and imaging. We used the RNAscope Multiplex Fluorescent Reagent Kit v2 protocol (ACD; no. UM 323100) to detect mouse *Tnfsf13b-C1*, *Aldh1l1-C2* using ACD-provided specific RNAscope™ probes. RNAscope™ 3-plex *DapB* of Bacillus subtilis strain and *Ubiquitin C* probes were defined as negative- and positive controls (ACD; no. 320871 and 320881). The *Tnfsf13b* probe was co-hybridized with an *Aldh1l1* probe to identify astrocyte. Probes were visualized by compatible Opal fluorophores (Opal 520, Opal 570 and Opal 650) and counterstained with DAPI before being mounted and coverslipped with Fluoromount-G. Slides were imaged within 2 weeks of applying a semi-permanent seal for extended storage in the dark at 4. Overview images were acquired by Axio Scan Z1 (Zeiss), and 40 magnification images were obtained through LSM 980 confocal microscopy (Zeiss). Higher power images were analyzed for *Tnfsf13b* positive puncta inside astrocyte outlines defined by tracing dense area of *Aldh1l1* signals surrounding DAPI ^59^.

### Behavioral analyses

Mice were habituated to the behavior room at least an hour before testing. Behavior in open-field and Elevated-plus maze tests were monitored through the EthoVisionXT (Noldus) tracking system. All tests were done during the light cycle.

### Open-field test (OFT)

Adult male and female mice were placed in the center of ENV-510 test chambers (Med Associates; 27.5 cm × 27.5 cm × 20.3 cm) equipped with infrared photobeams, and exploratory activity was recorded for 10 mins. The total distance explored and the duration of time spent in the center zone (13 cm × 13 cm) were analyzed.

### Elevated-plus maze (EPM)

Mice were placed in the central platform (7 × 7 cm) of an elevated plus maze apparatus (Med Associates) consisting of two open arms and two closed arms (each arm: 35 × 7 cm; closed arm walls: 22 cm in height). Behavior was recorded for 5 min using an overhead video camera. Total distance traveled, time spent in the open and closed arms, and the number of entries into open and closed arms were quantified by EthoVision XT tracking system (Noldus).

### Rotarod

Motor coordination and locomotor function were assessed using a five-lane rotarod apparatus (Ugo Basile, Stoelting) ^60^. Mice were placed on the rotating rod at an initial speed of 4 revolutions per minute (rpm), which accelerated linearly to 40 rpm over a 5-min testing period. Latency to fall from the rotarod was recorded.

### Statistical analysis

GraphPad Prism 10 Software was used. Data distribution normality and variance homogeneity were assessed using the Shapiro–Wilk test. Difference between groups was determined using unpaired two-sided Student *t* tests or a one-way analysis of variance (ANOVA) followed by Tukey *post hoc* test. For repeated-measures designs, including the rotarod test, two-way repeated-measures ANOVA with Sidak *post hoc* test was applied. Sample sizes were determined based on prior studies employing similar experimental paradigms. Data are presented as mean ± standard error of the mean (SEM). A *p* value < 0.05 was considered statistically significant; non-significant differences (*p* > 0.05) are not shown.

### Study approval

Animal procedures and protocols were approved by the Mayo Clinic Institutional Animal Care and Use Committee (protocol no. 2909-17) and were conducted in agreement with the NIH *Guide for the Care and Use of Laboratory Animals* (National Academies Press, 2011). Use of consented autopsy tissues was approved by Mayo Clinic Institutional Review Board (IRB#2067-99).

## Data availability

scRNA-seq data have been deposited in GEO and are publicly available from the date of publication (GSE351943). This paper does not report original code. Any additional information required to reanalyze the data reported in this paper is available from the lead contact upon request.

