## Supplementary Figures for "Astrocyte-microglia BAFF signaling mediates anxiety in AQP4 autoimmunity"

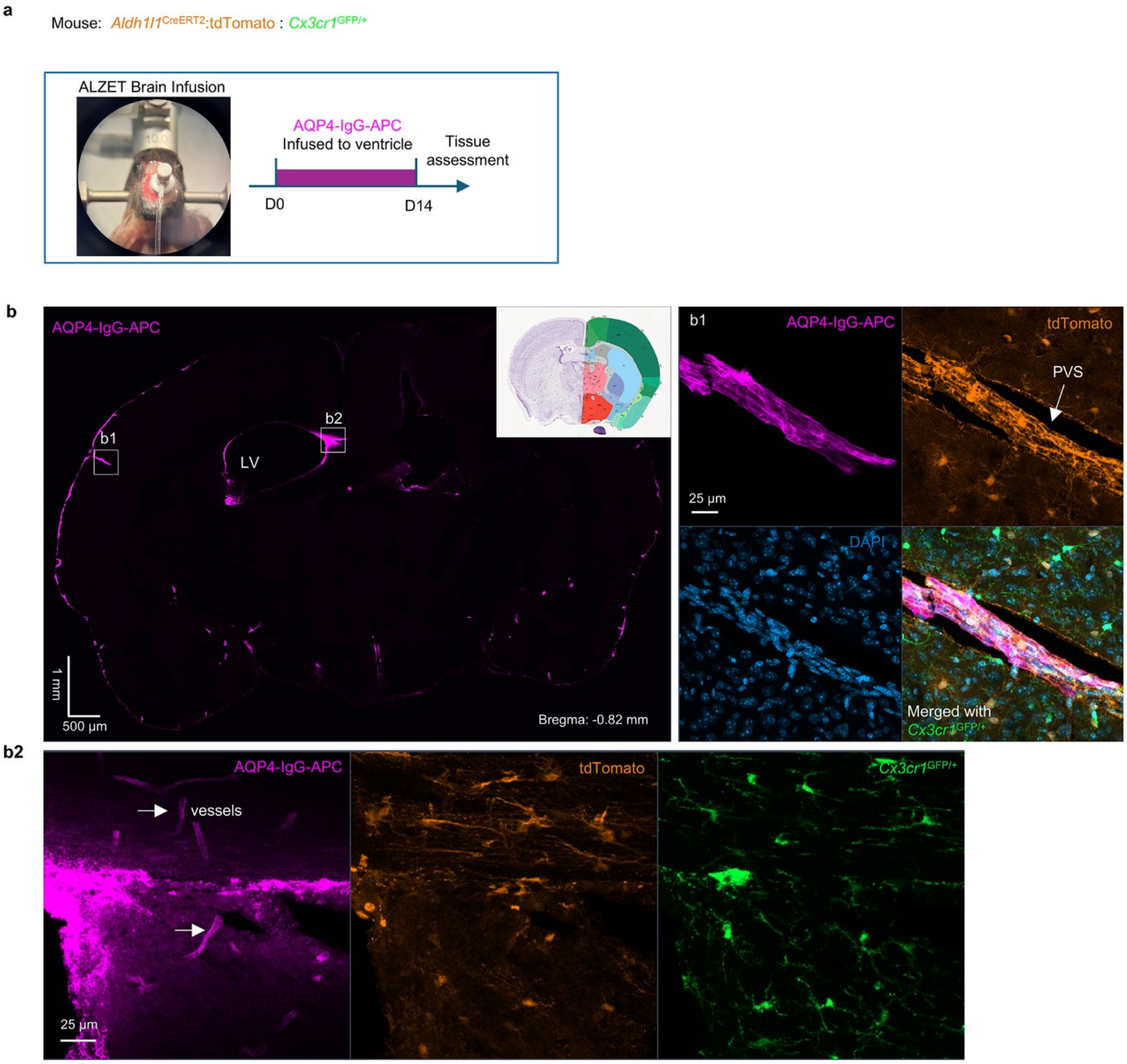


**Figure S1 AQP4-IgG infused into lateral ventricle via osmotic pump accesses the perivascular space and PFC parenchymal astrocytes**

a, Alzet osmotic pump inserted into the lateral ventricle (LV) of *Aldh1l1*$^{CreER}$: tdTomato: *Cx3cr1*$^{GFP/+}$ mouse for 14 days of AQP4-IgG-APC infusion.

b, Coronal brain section shows APC-conjugated AQP4-IgG distribution. b1, Higher magnification of boxed area shows a cortex-penetrating blood vessel with AQP4-IgG bound to AQP4 on astrocytic end-feet within the perivascular (Virchow-Robin) space (PVS); astrocytes are orange; microglia/macrophages are green. LV is lateral ventricle. b2, IgG colocalizing with end-feet of perivascular astrocytes near the lateral ventricle in Inset: corresponding brain anatomy at bregma -0.82 mm.

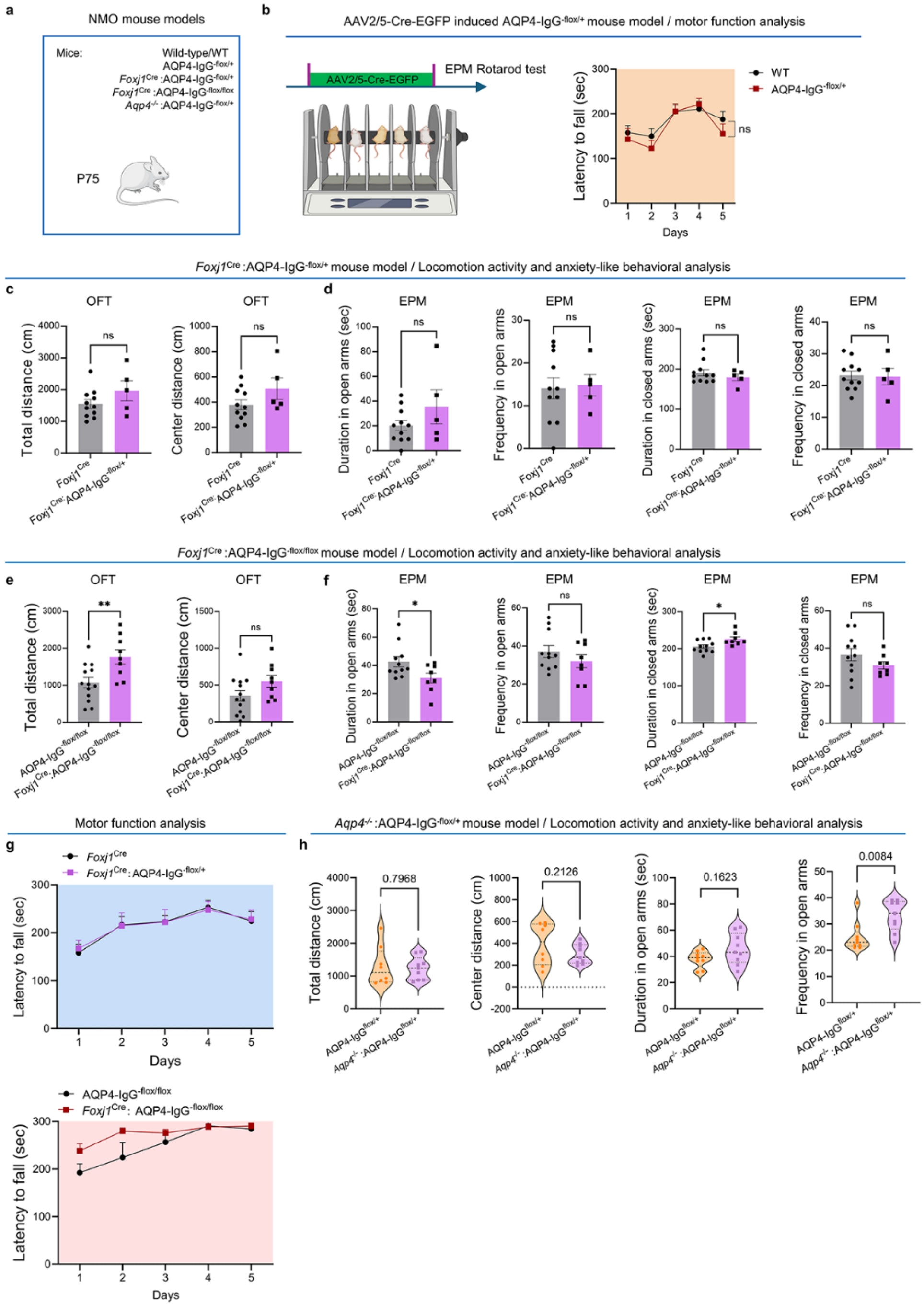

**Figure S2 Assessment of motor function and behavior in AQP4-IgG-secreting mice**

a, Behavioral analyses were performed in AQP4-Ig$G^{\text{-flox/+}}$ mice injected intracerebroventricularly with AAV2/5-Cre-EGFP and in controls; $Foxj1^{\text{Cre}}$:AQP4-Ig$G^{\text{-flox/+}}$ mice, $Foxj1^{\text{Cre}}$:AQP4-Ig$G^{\text{-flox/flox}}$ mice and $Aqp4^{\text{-/-}}$ : AQP4-Ig$G^{\text{-flox/+}}$ mice and the corresponding controls.

b, Motor function was assessed on 5 consecutive days, starting day 28 after AAV2/5-Cre-EGFP delivery to lateral ventricle (wild-type control mice, $n = 9$; AQP4-Ig$G^{\text{-flox/+}}$ mice, $n = 6$). Latency to fall analyzed by two-factor, two-way repeated measures ANOVA with Holm-Šídák *post hoc* test.

c, d, Locomotion activity (OFT) and anxiety-like behavior (assessed by elevated plus maze, EPM) were performed in $Foxj1^{\text{Cre}}$: AQP4-Ig$G^{\text{-flox/+}}$ mice ($n = 5$) and control mice ($n = 11$). two-way unpaired *t* test.

e, f, Locomotion activity (OFT), anxiety-like behavior (assessed by elevated plus maze, EPM) were performed in $Foxj1^{\text{Cre}}$: AQP4-Ig$G^{\text{-flox/flox}}$ mice ($n = 9$) and control mice ($n = 11$). two-way unpaired *t* test.

g, Upper, motor function (Rotarod test) was performed in $Foxj1^{\text{Cre}}$: AQP4-Ig$G^{\text{-flox/+}}$ mice ($n = 5$) and control mice ($n=14$); Lower, motor function (Rotarod test) was performed in $Foxj1^{\text{Cre}}$: AQP4-Ig$G^{\text{-flox/flox}}$ mice ($n = 9$) and control mice ($n=5$); two-factor, two-way repeated measures ANOVA with Holm-Šídák *post hoc* test.

h, Locomotion activity (OFT) and anxiety-like behavior (EPM) were assessed in $Aqp4^{\text{-/}}$ : AQP4-Ig$G^{\text{-flox/+}}$ mice ($n = 9$) and control mice ($n = 8$). Data analyzed by two-way unpaired *t* test; ns, not significant; $*p < 0.05$; $**p < 0.01$; $***p < 0.001$.

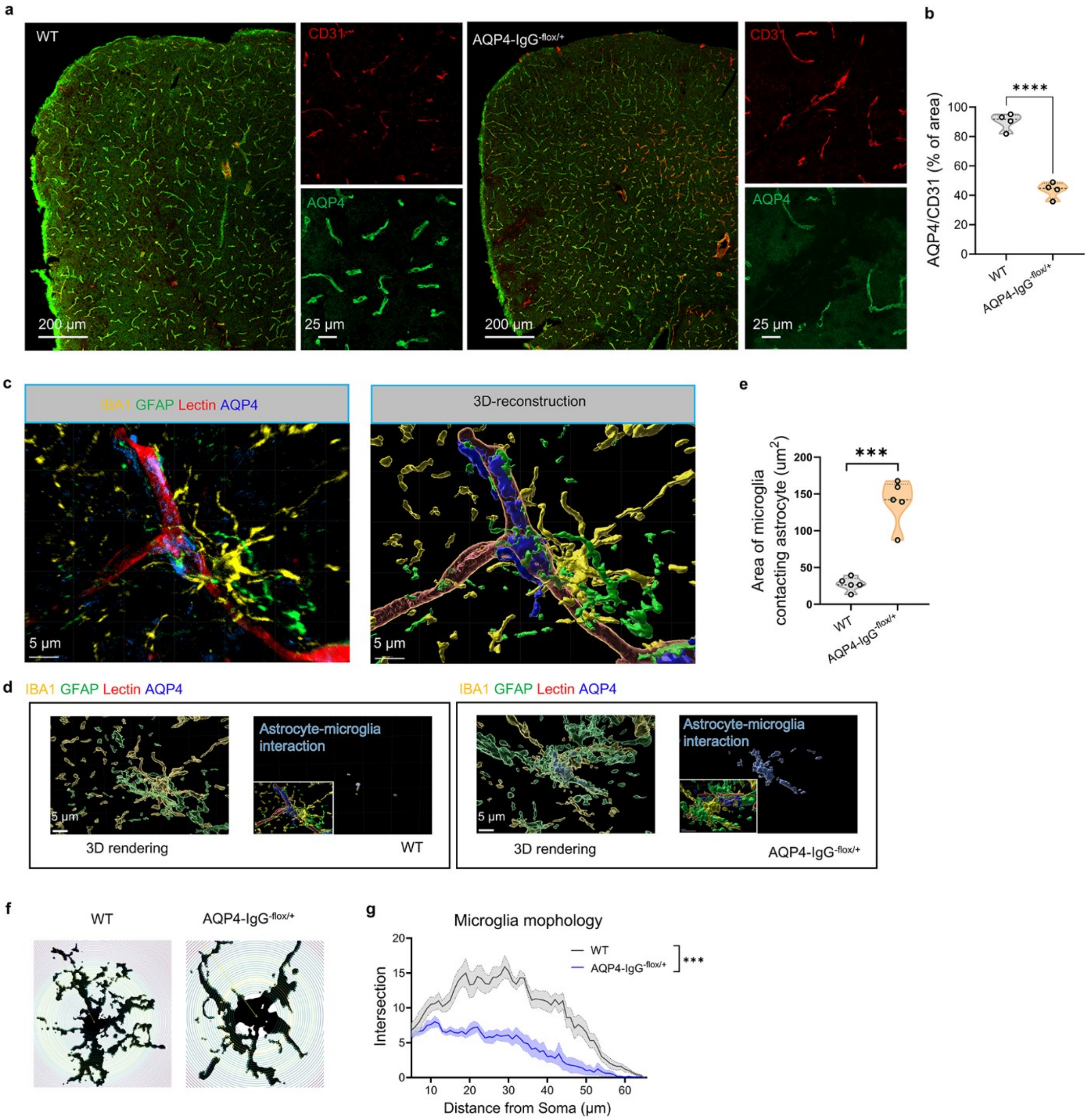


**Figure S3 AQP4 loss, microglia morphological changes and glial interaction in** prefrontal cortex of **mice with AQP4-IgG-induced hyperanxiety**

a, AQP4 immunoreactivity in astrocytic end-feet (green) is greatly reduced around CD31$^+$ blood vessel endothelia (red) in an AQP4-IgG$^{-flox/+}$ mouse by comparison with a wild-type mouse on day28 after AAV2/5-Cre-EGFP virus injection b, Image J quantification of $AQP4^+$ area relative to blood vessel area ($n$ = 4 mice per group).

c, Confocal image and Imaris 3D reconstruction of astrocyte-microglial interaction in proximity to a blood vessel of an autoantibody-secreting $\text{AQP4-IgG}^{\text{-flox+}}$ mouse. Tomato Lectin (red) stains the blood vessel; adherent $AQP4^+$ astrocytic endfeet (blue); astrocytic cytoplasm (perikarya and processes) containing $GFAP^+$ filaments (green); $IBA1^+$ microglia (yellow). Note: focal loss of AQP4 on segments of vessel.

d, 3D-reconstruction (d) and (e) quantification of microglia-astrocyte interaction/contact areas using Imaris software ($n$ = 5 mice/group).

f, Representative images of WT and activated microglia (Trainable Weka Segmentation).

g, Sholl analysis of microglial morphology in WT ($n$ = 10) and AQP4-IgG-secreting mice (n=13), day 28 after AAV2/5-Cre-EGFP injection.

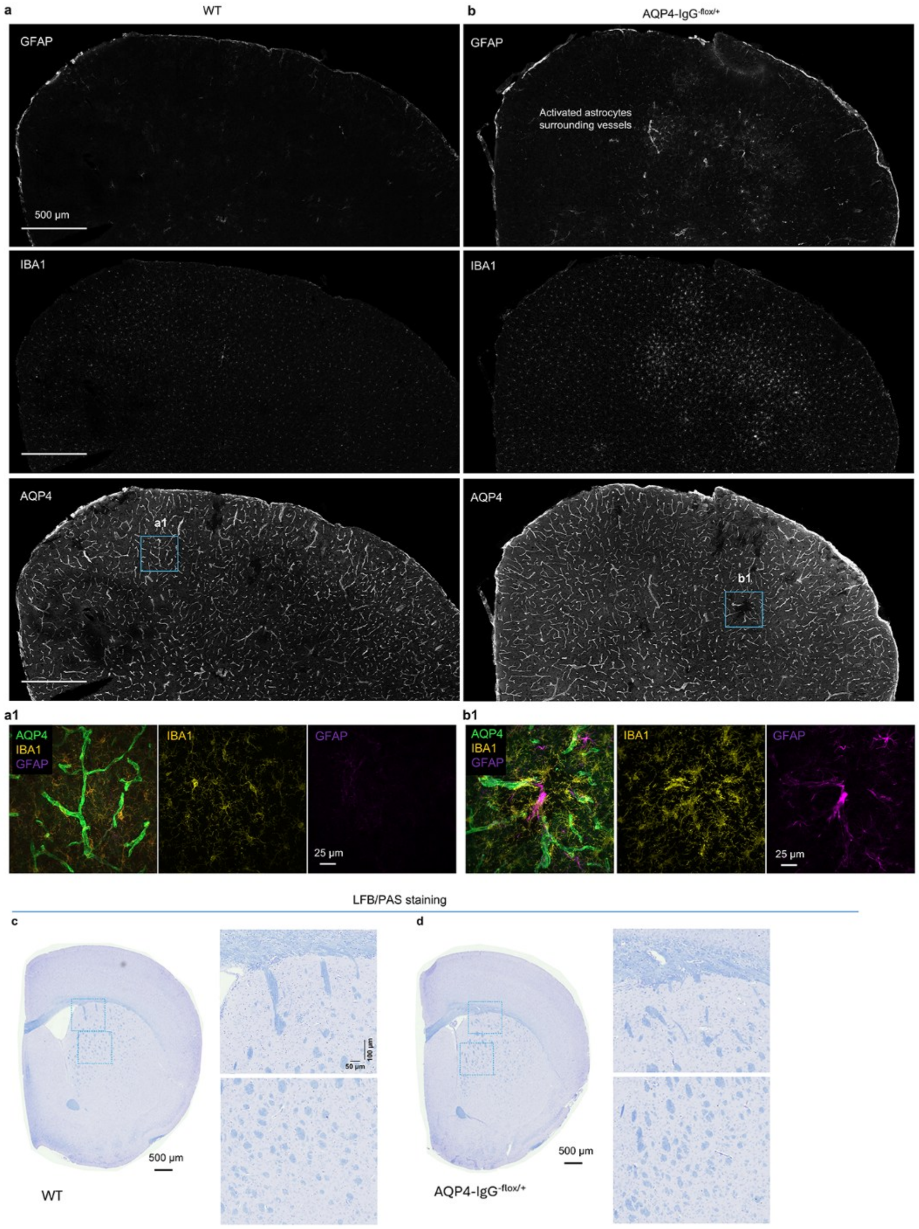


**Figure S4 Glial activation in prefrontal cortex of mice with AQP4-IgG-induced hyperanxiety**

a, b, By comparison with wild-type control mice (a), AQP4-IgG$^{\text{-flox/+}}$ mice (b, 28 days after AAV2/5-Cre-EGFP injection *i.c.v.*) exhibit glial activation (enhanced GFAP immunoreactivity in astrocytes and IBA1 in microglia). Activated astrocytes surrounding blood vessels in the parenchyma of AQP4-IgG$^{\text{-flox/+}}$ mice are highlighted by enhanced GFAP staining. Cortical AQP4 loss is subtle in overview. a1, b1, Higher-magnification of the boxed areas in (a) and (b) show activation of both astrocyte (magenta) and microglia (yellow) in an AQP4-IgG$^{\text{-flox/+}}$ mice compared to a wild-type control mouse.

c, d, LFB/PAS stain shows preservation of myelin (blue) in the PFC overview of both a wild-type control mouse (c) and an AQP4-IgG$^{\text{-flox/+}}$ mouse (d). Higher magnification views of the dashed boxes are on the right.

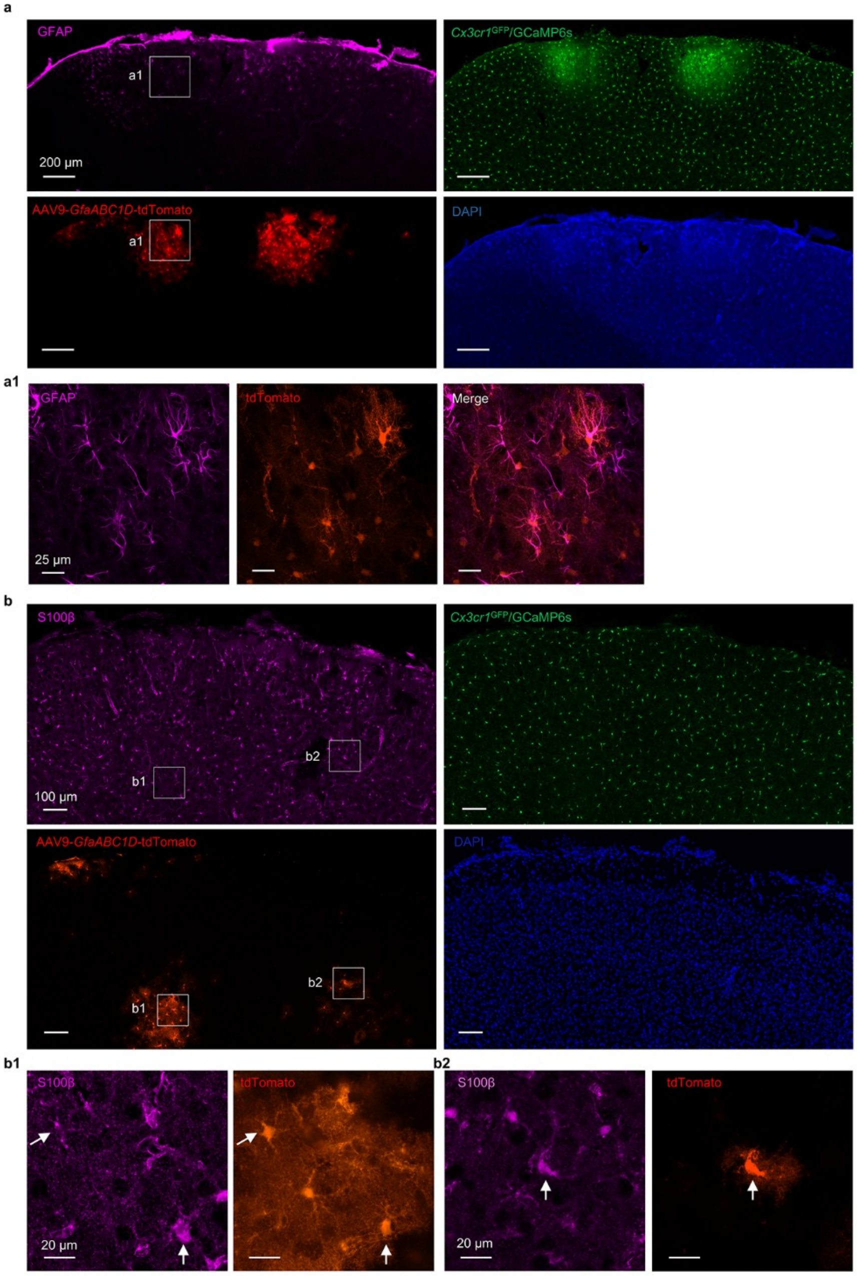


**Figure S5 AAV-GfaABC1D vector targets astrocytes to express tdTomato *in vivo***

a, b, Confocal fluorescence prefrontal cortex images of immunostaining in *Cx3cr1*-GFP mice following intracranial co-injection of AAV9-*GfaABC1D*-tdTomato (to label astrocytes) and AAV9-CaMKII-GCaMP6s (to visualize neuronal calcium activity). Astrocytes were identified by GFAP or S100β immunoreactivity (magenta) and tdTomato expression (red); microglia are green (genetically tagged) and nuclei are blue (DAPI). a1, Higher-magnification images of the boxed region in a show colocalization of GFAP and tdTomato signals.

b1, b2, Higher-magnification images of the boxed regions in b, show colocalization of S100β (magenta) and tdTomato (orange) signals.

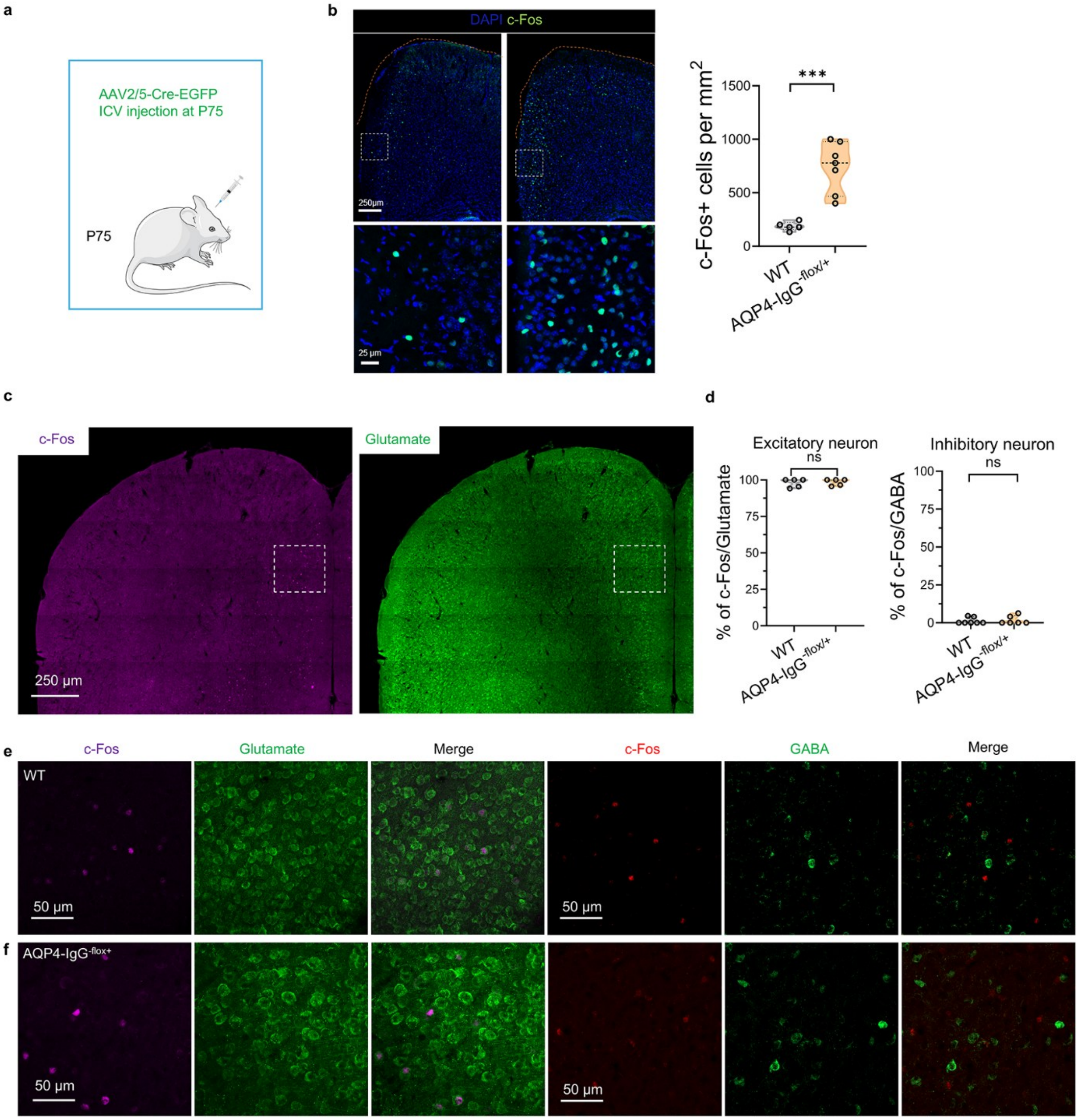

**Figure S6 Choroid epithelial-targeted induction of AQP4-IgG secretion causes glutamatergic neuronal hyperactivity in prefrontal cortex**

a, AAV2/5-Cre-EGFP virus injected into one lateral ventricle on postnatal day 75.

b, Representative images and quantification of c-Fos (green), an early gene activation marker, in PFC of WT (left) and AQP4-Ig$G^{\text{-flox/+}}$ (right) mice on day 28 after AAV2/5-Cre-EGFP injection.

c, Confocal tile-scan images of WT mouse PFC stained with anti-c-Fos and anti-glutamate antibodies. Higher-magnification images of both WT and AQP4-IgG secreting mice (below) are from regions represented by boxed areas.

d, Quantification of proportion of activated excitatory ($\text{c-Fos}^{+}\text{Glutamate}^{+}$) and inhibitory neurons ($\text{c-Fos}^{+}\text{GABA}^{+}$) among the total population of c-Fos activated neurons in WT and $\text{AQP4-IgG}^{\text{-flox/+}}$ mice ($n$ = 5 mice per group).

e, f, Representative split and merged high-magnification images of the boxed area of WT (e) and $\text{AQP4-IgG}^{\text{-flox/+}}$ (f) mice on 28 days after AAV2/5-Cre-EGFP injection.

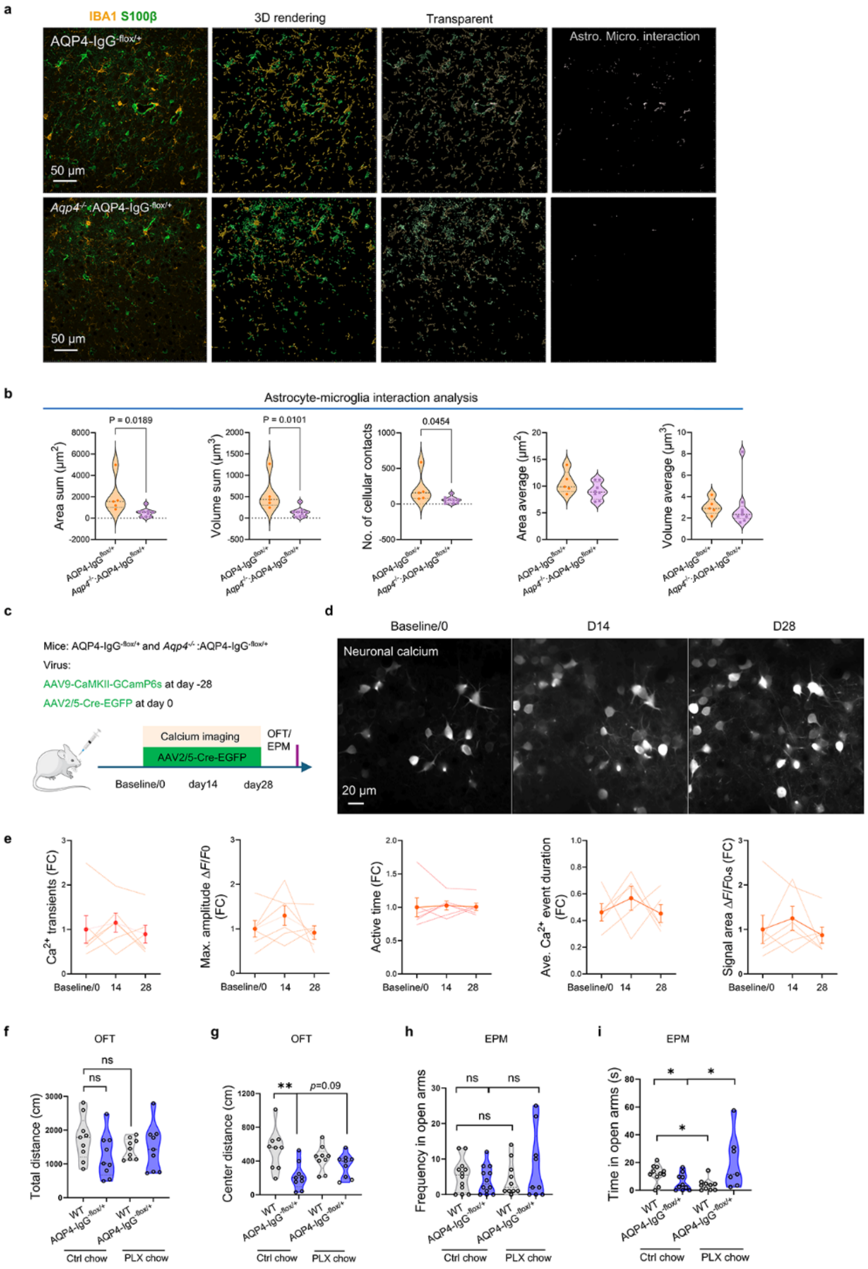


**Figure S7 Astrocyte-microglia interaction in the PFC of AQP4-IgG-secreting mice and *Aqp4* knock-out AQP4-IgG-secreting mice on day 28**

a, Confocal images, and 3D rendering by Imaris, of astrocytes (S100$\beta^+$, green) interacting with microglia (IBA1$^+$, orange).

b, Quantification of astrocyte-microglia interactions, including total contact area, total contact volume, number of contact sites, mean contact area and mean contact volume ($n$ = 5 mice per group, dots represent confocal z-stack images).

c, Experimental design for *in vivo* two-photon imaging of neuronal $Ca^{2+}$ activity in AQP4-IgG$^{\text{-flox/+}}$ and *Aqp4*$^{\text{-/-}}$: AQP4-IgG$^{\text{-flox/+}}$ mice. AAV9-*CaMKIIα*-GCaMP6s was injected into the PFC parenchyma on day −28; AQP4-IgG synthesis by choroid epithelium was induced on day 0, by i.c.v. injection of AAV2/5-Cre-EGFP. Separate experimental groups were set up for day 28 testing by OFT and EPM.

d, Two-photon images show prefrontal neuronal $Ca^{2+}$ activity in a set of neurons studied on days 0, 14 and 28 after induction of AQP4-IgG synthesis.

e, Progressive quantification of $Ca^{2+}$ transients, maximal amplitude of $Ca2^{+}$, active time (firing) and average $Ca^{2+}$ event duration, signal area in *Aqp4*$^{\text{-/-}}$: AQP4-IgG$^{\text{-flox/+}}$ mice after induction of AQP4-IgG secretion ($n$ = 6 mice per group). FC = fold change.

f, g, Open field test (OFT) results show total distance traveled (f) and distance traveled in the center (g) on day 28 after induction of AQP4-IgG synthesis, with or without microglia ablation by PLX chow ($n$ = 9 mice per group).

h, i, Elevated-plus maze (EPM) results show the frequency of entries into the open arms (h) and time spent in the open arms (i) on day 28 after induction of AQP4-IgG synthesis, with or without microglia ablation ($n$ = 9-12 mice per group).

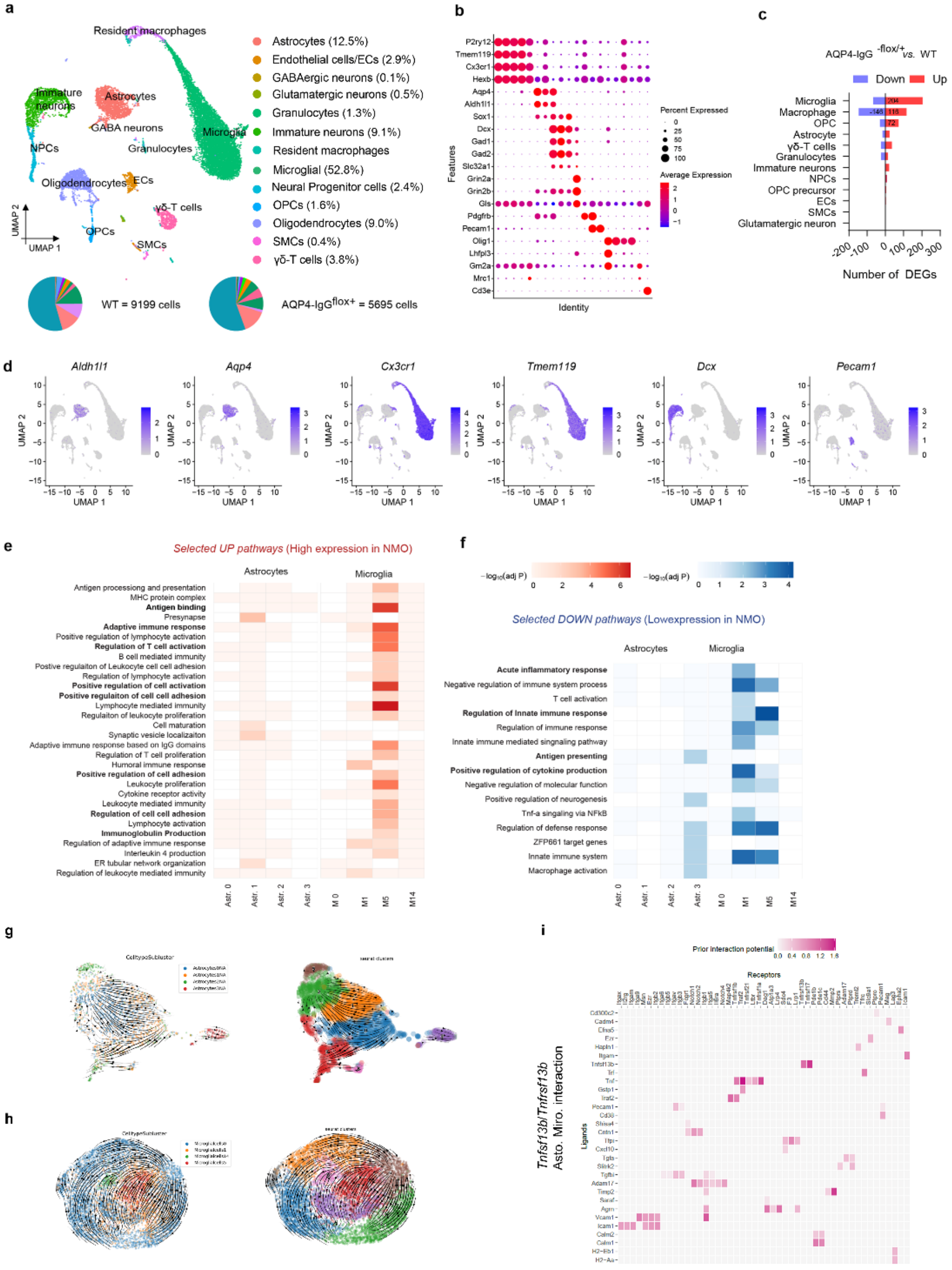


**Figure S8 Single-cell RNA sequencing analysis of astrocyte and microglial clusters in the prefrontal cortex and their phenotypic characterization**

a, UMAP plot of all cell clusters identified by unsupervised clustering analysis 9,199 cells from PFC of six WT mice and 5,695 cells from PFC of six AQP4-Ig$G^{flox/+}$ mice) (upper). Fractions of each cell Seurat cluster are color-coded (below). OPC, oligodendrocyte progenitor cells; ECs, endothelial cells; SMCs smooth muscle cells; NPCs, neural progenitor cells; GABA neurons, GABAergic neurons.

b, Dot plot showing feature genes for 20 scRNA-seq-captured annotated cell subclusters. Average gene expression and cell population expression are depicted as log-normalized scaled expression and percentage, respectively.

c, Bar graphs depicting the frequency of downregulated or upregulated differentially-expressed genes (DEGs) in cell groups from WT mice and AQP4-Ig$G^{flox/+}$ mice (adjusted *P* value $\leq 0.05$ and |average $\log_2$ fold change| $\geq 0.5$).

d, UMAP feature plots of the representative astrocyte marker genes (*Aldh1l1*, *Aqp4*), microglial homeostatic genes (*Cx3cr1*, *Tmem119*), immature neuron gene (*Dcx*) and endothelial cell gene (*Pecam1*) expression in various annotated cell clusters.

e, f, Selected pathways upregulated (e, red heat map) and downregulated (f, blue heat map) indicated by enrichment of DEGs in astrocyte clusters and microglial clusters. Bar graph indicates the number of DEGs associated with each significant pathway; significance at adjusted *P* values below 0.05.

g, h, Left, RNA velocity derived from the dynamic model for astrocyte subcluster (g) and microglia subcluster (h) are visualized as streamlines in a single-cell RNA velocity analsyis tool (scVelo). Right, The dynamic model accurately delineates the trajectory of mRNA transcription states within astrocyte subclusters.

i, NicheNet’s ligand-target matrix denotes the regulatory potential between astrocyte-ligands and target receptors from microglia cluster. *Tnfsf13b*/*Tnfrsf13b*, *Tnfsf13b*/*Tnfrsf17* were predicted, suggesting astrocyte-microglia interaction invloving BAFF (encoded by *Tnfsf13b).*

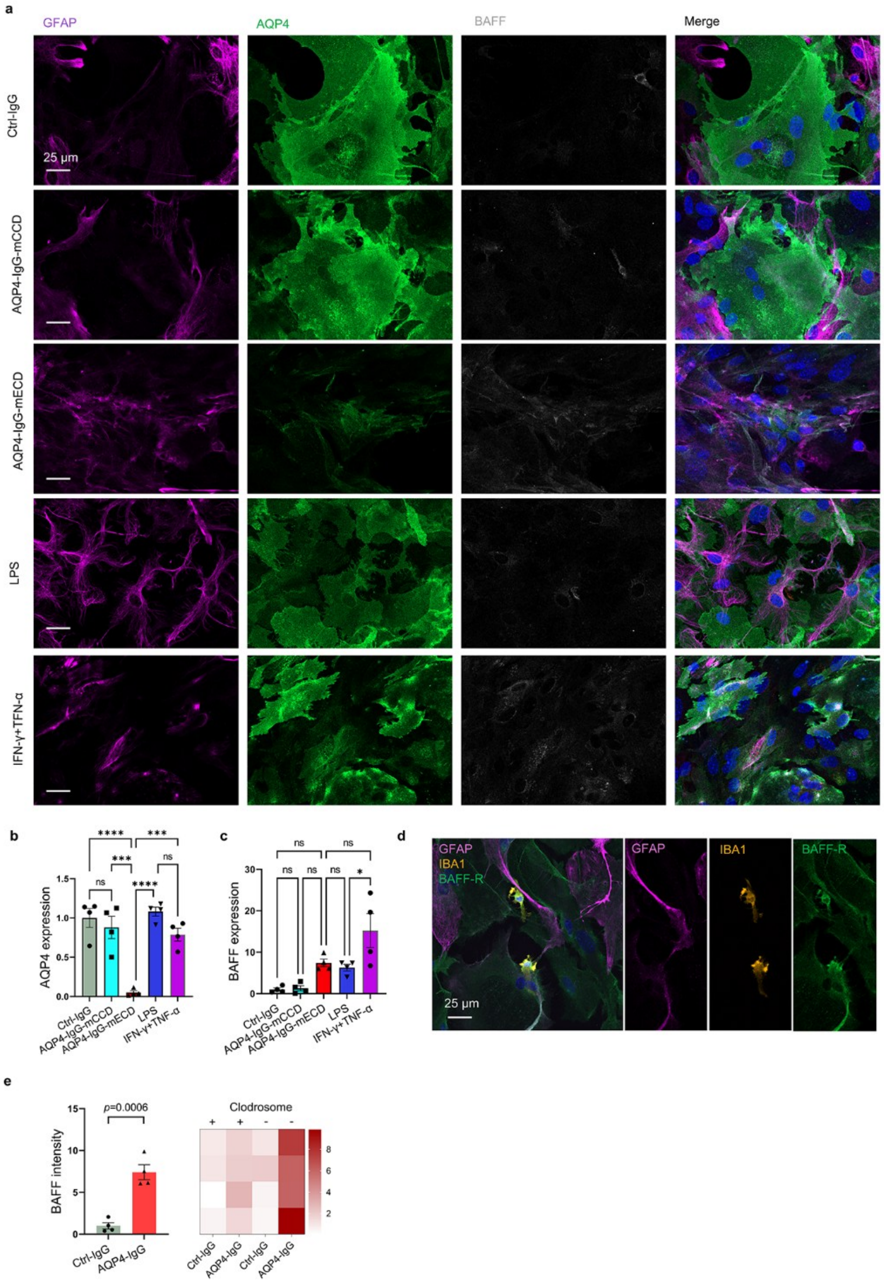



**Figure S9 Microglia are required for pathogenic AQP4-IgG to upregulate BAFF in cultured mouse astrocytes**

a, Primary mouse glial cultures exposed to control IgGs (mouse polyclonal IgG, nonpathogenic monoclonal mouse anti- AQP4 cytoplasmic C-terminal domain (CCD, m5), pathogenic monoclonal mouse $IgG_1$ reactive with the AQP4 extracellular domain (ECD, m21), LPS or proinflammatory cytokines (IFN-γ plus TNF-α). Cytoplasmic BAFF immunoreactivity was visible 48 hrs after adding the pathogenic AQP4-IgG, LPS or cytokines, but not after control IgGs. Astrocytes are identified by AQP4 and GFAP immunoreactivities; DNA is blue (DAPI). IgGs added to culture, 0.5 mg/mL.

b, c, Cellular AQP4 (b) and BAFF (c) were quantified from fluorescence intensity of images in a. Note AQP4 loss (internalization/degradation) induced by pathogenic (extracellular domain-reactive) AQP4-$IgG_1$.

d, BAFF receptors (green) are expressed constitutively by microglia ($IBA1^+$, orange) and astrocytes ($GFAP^+$, magenta) in untreated mixed glial cell culture.

e, Left, Cellular BAFF was quantified from fluorescence intensity of astrocyte cells

Microglia were depleted by treating the culture with Clodrosome (100 μg/mL) before subculture. Statistical analyses: one-way ANOVA with Tukey's multiple comparisons test and two-way unpaired Student *t* test in b-e. ns, not significant; $*p < 0.05$; $**p < 0.01$; $***p < 0.001$; $****p < 0.0001$.

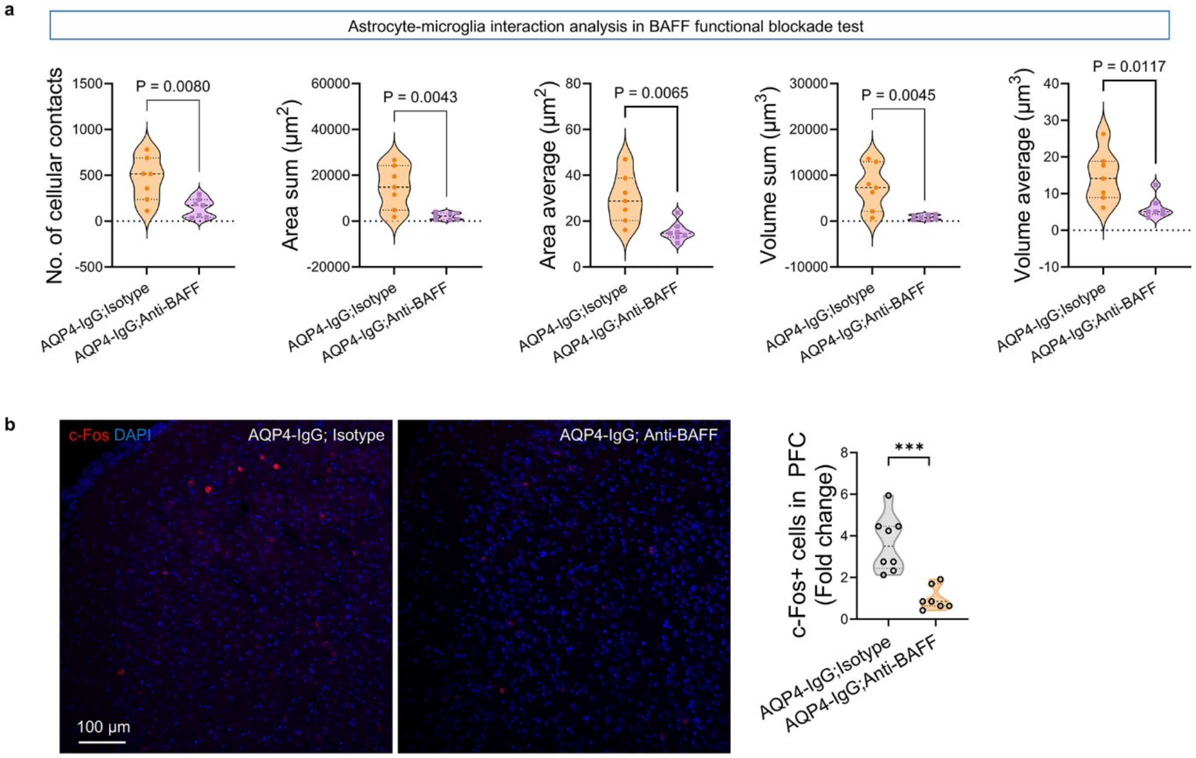


**Figure S10 Astrocyte–microglia interactions and c-Fos expression in the PFC following infusion of pathogenic AQP4-IgG with or without anti-BAFF.**

a, Quantification of astrocyte–microglia interactions, including the number of contact sites, total contact area, mean contact area, total contact volume and mean contact volume ($n = 4$ mice per group; each dot represents a confocal z-stack).

b, Confocal images and quantification of c-Fos immunoreactivity (red) in the PFC of mice infused with AQP4-IgG alone (left) or AQP4-IgG combined with anti-BAFF (right). Nuclei are counterstained with DAPI (blue).

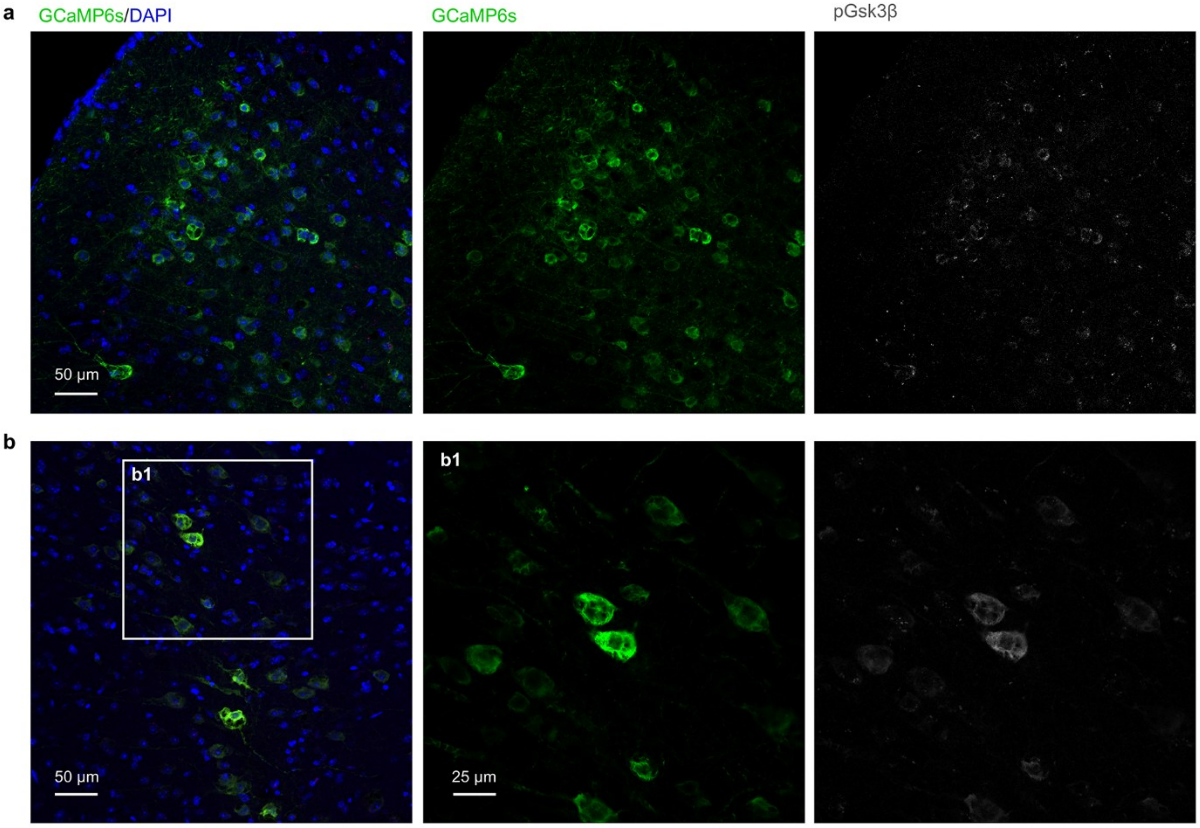


**Figure S11**. **Phosphorylated Gsk3β expression in excitatory neurons**

a, b, Representative images of phosphorylated Gsk3β (pGsk3β, grey) in $Ca^{2+}$-firing neurons (GCaMP6s, green) within the PFC of autoantibody-secreting AQP4-$IgG^{flox/+}$ mice.

b1, High magnification of the boxed area in (b) shows colocalization of neuronal GCaMP6s and pGsk3β.

**Supplementary Video 1. AQP4-IgG infused into lateral ventricle via osmotic pump accesses the perivascular space**

Imaris 3D reconstruction of astrocyte ($Aldh1l1^{\text{CreER}}$: tdTomato), microglia ($Cx3cr1^{\text{GFP/+}}$), AQP4-IgG (APC-conjugated), nucleus (DAPI), in proximity of a penetrating blood vessel of cortex at 14 days of AQP4-IgG-APC infusion. Astrocyte (orange); microglia (green); AQP4-igG (magenta); nuclei (blue).

**Supplementary Video 2. Astrocyte-microglia interaction and neuronal calcium stimulated by AQP4-IgG in CSF**

Time lapse two-photon imaging of a single set of cells illustrates progressive astrocyte-microglia interaction (astrocyte, tdTomato; microglia, $Cx3cr1^{\mathrm{GFP/+}}$) and neuronal calcium activity nearby (AAV9-*CaMKII*-GCaMP6s) over a 30 min period on days 0, 3 and 7 of control IgG and AQP4-$\mathrm{IgG_1}$ (mECD) injections.

**Supplementary Video 3. *In vivo* two-photon imaging of neuronal calcium activity in GCaMP6-expressing neurons in the PFC of awake, head-restrained WT mouse**

Time lapse two-photon imaging illustrates neuronal calcium activity in the PFC of WT mice on days 0, 14, and 28 after i.c.v. administration of AAV2/5-Cre-EGFP. Imaging was performed for 30 min at each time point at a rate of 1 frame per second.

**Supplementary Video 4. *In vivo* two-photon imaging of neuronal calcium activity in GCaMP6-expressing neurons in the PFC of awake, head-restrained transgenic NMO mouse model**

Time lapse two-photon imaging illustrates neuronal calcium activity (AAV9-*CaMKIIα*-GCaMP6s, green) in the PFC of the AQP4-$\mathrm{IgG}^{\text{-flox/+}}$ mice on days 0, 14, and 28 after i.c.v. administration of AAV2/5-Cre-EGFP. Imaging was performed for 30 min at each time point at a rate of 1 frame per second.

**Supplementary Video 5. *In vivo* two-photon imaging of neuronal calcium activity in GCaMP6-expressing neurons in the PFC of awake, head-restrained *Aqp4* knock-out AQP4-IgG-secreting mouse**

Time lapse two-photon imaging illustrating neuronal calcium activity (AAV9-*CaMKIIα*-GCaMP6s, green) in the PFC of the $Aqp4^{-/-}$: AQP4-$\text{IgG}^{\text{-flox/+}}$ mice on days 0, 14, and 28 after i.c.v. administration of AAV2/5-Cre-EGFP. Imaging was performed for 30 min at each time point at a rate of 1 frame per second.

**Supplementary Video 6. *In vivo* two-photon imaging of neuronal calcium activity in GCaMP6-expressing neurons in the PFC of awake, head-restrained *MHCI* knock-out AQP4-IgG-secreting mouse**

Time lapse two-photon imaging illustrating neuronal calcium activity (AAV9-*CaMKIIα*-GCaMP6s, green) in the PFC of the $MHCI^{-/-}$: AQP4-$\text{IgG}^{\text{-flox/+}}$ mice on days 0, 14, and 28 after i.c.v. administration of AAV2/5-Cre-EGFP. Imaging was performed for 30 min at each time point at a rate of 1 frame per second.
